# Circling behavior and dopaminergic neurodegeneration in the Tshr*^hyt^* mutant mouse: an advantageous model for Parkinson’s disease research

**DOI:** 10.64898/2026.12.03.768667

**Authors:** Andrea R. Wiggins, Cynthia K. Abrams, Christina Twiggs, Eric Walters

**Affiliations:** Department of Genetics & Human Genetics, Howard University College of Medicine; Department of Biochemistry & Molecular Biology, Howard University College of Medicine; Department of Biology, Howard University

## Abstract

Parkinson’s disease (PD) is characterized by degeneration of nigrostriatal dopaminergic neurons (DANs), but the mechanisms underlying its etiology are unclear. The Tshr*^hyt^* hypothyroid (*hyt*) mutant mouse harbors a dominant-negative Pro556Leu mutation in the IV transmembrane domain of the thyrotropin receptor (TSHR) that disrupts signaling and downstream effector mechanisms. Previous studies report that Tshr homozygous Tshr*^hyt/hyt^* mutants exhibit spontaneous circling behavior and loss of tyrosine hydroxylase (TH+). DANs in the substantia nigra (SN). In this study, we performed sib-pair mating to profile inheritance of the circling trait. Pedigree analyses show that circling segregates as an autosomal recessive trait, dependent on (*+/hyt*) or (*hyt/hyt*) zygosity, without sex bias. Directional circlers arise from allele-specific effects (*c₁* = counterclockwise; *c₂* = clockwise) at the same locus (*c₁ > c₂*), and demonstrates recessive segregation at two independent loci, consistent with the two-locus epistatic model. Circling trait displays incomplete penetrance, appearing sparsely in heterozygotes (*+/hyt*). Treatment of mice with L-DOPA effectively attenuated circling within 0.5hr, and demonstrated a transient impact. Immunoblotting of SN in non-circling and circling homozygotes revealed a 60% reduced TH expression alongside a 56% decrease in dopaminergic neuroprotective GPR37. Astroglial markers GFAP and IBA1 showed increases and decreases, respectively, in SN of circling mice compared to non-circlers. Endogenous expression of tau and α-synuclein in circling mice reinforces the importance of these factors DAN, and DA regulation in nigrostriatal regions. These findings suggest the importance of extrathyroidal TSHR signaling in dopaminergic homeostasis. The Tshr*^hyt^* mutant mouse as a model to elucidate mechanisms of nigrostriatal neurodegeneration, therapeutic intervention, and PD-related pathology is warranted.

## Introduction

Parkinson disease (PD) is a progressive neurodegenerative disease that primarily affects movement and various abnormalities of postural stability. The mechanisms underlying its etiology of PD are elusive, however the consensus of research findings indicate complexities of genetic, epigenetic, and environmental factors whose interaction, to various degrees, play a major role in disease pathophysiology. PD is fundamentally characterized by a severe deficit of dopamine (DA), often resulting from the loss of DA synthesis and dopaminergic neurons (DANs) of the substantia nigra. Models of PD employ a myriad of transgenic mouse models that harbor genetic manipulations (*LRRK2, SNCA, PINK1, PRKN* etc.) to characterize risk factors for development of the disease [1]. In addition, the use of targeted toxichemical (6-OHDA, MPTP, MPP) ablation of DANs has identified anatomical pathways that correlate with DA synthesis, neurodegeneration, and accompanied movement disorders. While these models often replicate many aspects of human PD, none mimic the disease completely. To be sure, the complexity of PD affords the importance of approaches that reinforce both universal and novel cellular and biochemical architectures that contribute to DAN dysfunction and PD pathology.

The Tshr*^hyt^* mutant mouse harbors a dominant negative point mutation in the IV transmembrane domain (Pro556Leu) of the thyrotropin receptor (TSHR), accompanied by thyroid hypoplasia (hypothyroidism), compromised bone density, fertility, and dwarfism [2–4]. Interestingly, Kincaid [5] reported that a subset of Tshr*^hyt^* homozygotes (*hyt/hyt*) displayed spontaneous, unilateral circlers behavior that was accompanied by significant losses of TH+ immunoreactive (DANs) in the substantia nigra (SN) and ventral tegmental (VTA) brain regions (2001). These observations raise intriguing questions regarding TSHR function in brain tissue and the significance of the Tshr*^hyt^* mutation on DA regulation and homeostasis DANs in the nigrostriatal pathway.

In recent years, the expansive work reveals the importance of TSHR signaling in extrathyroidal tissues. The complexity of TSHR synthesis and processing, ligand receptor interaction, receptor crosstalk, oligomeric dynamics, and downstream effector mechanisms within a host of extrathyroidal regions are subject to both thyroid hormonal and non-hormonal regulation [6]. Identification of domain-specific genetic mutations negatively impacts TSHR activation, contributing to its pathophysiology [7–9]. Localization of TSHR in the cortex, amygdala, cerebellum, and other brain regions [10], suggests its importance in neuronal maintenance and function. Gene-specific knockout of TSHR expression in the hippocampus undermines neurogenetic regulation and granule cell dynamics associated with learning and spatial memory [11,12]. These findings are consistent with some reports that reveal differential expression of TSHR in temporal and frontal lobes of Alzheimer’s disease and Down syndrome patients ^10^ and suggest potential roles for TSHR in neurodegenerative disorders. The influence of TSHR expression and signaling in nigrostriatal neuronal function remains unclear.

In this study, we extend the analyses of DANs deficits in the SN of Tshr*^hyt^* circling mutants, with particular emphasis toward identifying genetic inheritance, behavioral, and molecular signatures that distinguish circling Tshr-*hyt* mutants from their non-circling cohorts. We report that the inheritance of the circling trait is transmitted alongside the Tshr-hyt mutation, with strong evidence that the circling trait segregates in an autosomal recessive manner with allelic heterogeneity. Treatment of circling mice with L-DOPA briefly attenuates circling behavior, suggesting that DA dysregulation contributes to postural instability and perseverative motor behavior. Finally, deficits in tyrosine hydroxylase expression in the SN are accompanied by altered expression profiles of neuroprotective, neuroinflammatory factors, in addition to changes in endogenous Tau and α-synuclein. The features of Tshr*^hyt^* circling and non-circling mutants are amenable for *in vivo* protocols of therapeutic screening and efforts to elucidate mechanisms that underlie hallmarks of PD pathophysiology.

## Materials and Methods

### Animals and Genotyping

Original breeding pairs of wild type (+/+) or heterozygous (+/hyt) Tshr*^hyt^* mice were obtained from Dr. Edward Walsh at The Boys Town National Research Hospital (Omaha, Nebraska) and the Jackson Laboratory (CBy.RF-Tshr*^hyt^*) to establish a colony. All mice were cared for according to the Association for Assessment and Accreditation of Laboratory Animal Care (AAALAC), and treatment protocols were approved by the Howard University Institutional Animal Care and Use Committee (IACUC). Mice were housed under standard conditions in a temperature-controlled room in polycarbonate cages (25cm x 46cm x15cm), on a 12-h light/dark cycle and given access to food and water *ad libitum*. Genotyping of wild-type (*+/+*), heterozygous (*hyt/+)*, and homozyous (*hyt/hyt*) mice was performed by tail tip DNA isolation, followed by PCR amplification (forward FWD5’-ACCTGCTTCTCATTGCCTC-3’ REV5’-GAAGATCAACACAGCCATCC-3’ and dideoxy sequencing (Sequetech, Mountain View, CA) of identify presence or absence of the *hyt* mutation *Tshr* point mutation in transmembrane domain IV [13].

### Criteria for Breeding of Non-circlers and Circling Tshr-hyt Mice

Heterozygote (*hyt/+)* males were placed with individual female heterozygote (*hyt/+)* and wild type (*+/+*) mice to breed for three consecutive days. When necessary, male homozygous mice chosen as breeders received T_4_ supplementation [0.0003%] in their water to ensure fertility and enhance successful mating. Female breeders were checked for vaginal plugs (a gelatinous secretion that hardens between male and female mice after copulation has taken place) following copulation periods and daily at or near the 21-day gestational period for pregnant dams and litters. The birth dates of the litters were recorded and on postnatal day 21, offspring from each litter were weaned, separated by sex, ear punched for identification and placed into separate cages. Littermates with reduced body length and weight were classified as homozygotes (*hyt/hyt*) by somatic developmental differences (as reported by Kincaid ^5^) and confirmed by genotyping. Mating among littermates was conducted if the sex among each respective litter was present to create a consanguineous population. The advantage of this breeding scheme allowed for sib-pair modeling associations, under the hypothesized potential for higher numbers of circling phenotypes among (*hyt/hyt*) progeny.

### Circling Behavior

Circling analyses were conducted in similar fashion to original protocols ^5^. Each animal was assessed for circling in a clean flat bottomed, rectangular polycarbonate box with fresh bedding, and tests were recorded between 1000 and 1600 h in quiet room (lights on). Mice were designated as circlers when they complete a continuous, full 360° revolution in either the clockwise or counterclockwise direction in a repetitive manner. Circling behavior was quantitated by calculating the number of circles (rotations)/min for a total observation time of 5 minutes in a clockwise or counterclockwise direction. Age of onset data for circlers behavior were analyzed using statistical approaches appropriate for skewed and discontinuous distributions. To estimate the central tendency of onset ages, the median and mean were obtained using nonparametric bootstrap resampling (10,000 iterations), and 95% confidence intervals (CIs) were derived using the bootstrap percentile method [14], which does not assume normality and is robust to right-skewed data. The proportion of animals exhibiting circlers by specific developmental windows (e.g., ≤60 days and ≤90 days), as well as the proportion of late onset cases (≥241 days), was calculated using Wilson score 95% CIs, chosen for their superior accuracy with binomial proportions [15]. Age of onset values were summarized within fixed age bins, and sensitivity analyses were performed to evaluate the impact of different treatments of the open-ended final bin. These analyses confirmed that the statistical estimates were not dependent on assumptions about the upper tail of the distribution.

### Immunohistochemistry

To obtain brain tissue sections for immunohistochemistry analysis, mice were anesthetized with pentobarbital and perfused transcardially with Zenker’s fixative for tissue processing according to previously published protocols [16]. After decapitation and removal of the skin and soft tissues of the head, the brains were post-fixed and infiltrated with sucrose. Serial sections were cut along the coronal axis and adhered to Superfrost Plus (Fisher Scientific, PA) slides. To ensure coverage of the entire rostro-caudal extent of the SN tissues were collected at – 4.04 mm to – 2.46 mm (Bregma) [17]. For single labeling, SN tissue sections were blocked with normal horse serum, incubated overnight in primary antibody (rabbit anti-tyrosine hydroxylase, 1:500, Millipore), followed by peroxidase-conjugated goat anti-rabbit secondary antibody. Signals were developed using standard diaminobenzidine methodology.

### Western blot analysis

Substantia nigra (SN) of homozygous (*hyt/hyt)* circlers and non-circlers mice were microdissected and stored at -80°C. Samples were homogenized in ice-cold 1M Tris-SDS buffer containing protease cocktail inhibitors, and protein concentrations were determined spectrophotometrically [18]. Proteins were separated using 4-12% denaturing SDS-PAGE, transferred onto polyvinylidene difluoride (PVDF) membranes (Millipore Corporation), and incubated with primary and species-specific peroxidase conjugated antibodies. Development and visualization of immunoblots was performed with 3,3’ diaminobenzidine tetrahydrochloride (DAB) or chemiluminescent detection methods (VersaDoc 3000). Densitometric analyses of blot signals were conducted using ImageJ software and subjected to Student’s t-test analysis (p< 0.05) and normalization to β-actin or albumin.

## Results

### Genotyping of the Tshr^hyt^ mice

Littermates with reduced body length and weight can be phenotypically classified as homozygotes (*hyt/hyt*) by visible somatic developmental differences when compared to their heterozygous or wild type siblings [5] (Fig 1A). Screening of genomic DNA from tail biopsy tissue confirmed the genotypes of wild type (*+/+*), heterozygote (*+/hyt*), and homozygote (*hyt/hyt*) born from initial parental matings. Fig 1B-D identifies the amplified 497-bp PCR amplicon of the *Tshr* that encodes the presence or absence of the Pro556Leu in the IV transmembrane domain.

**Fig 1.**
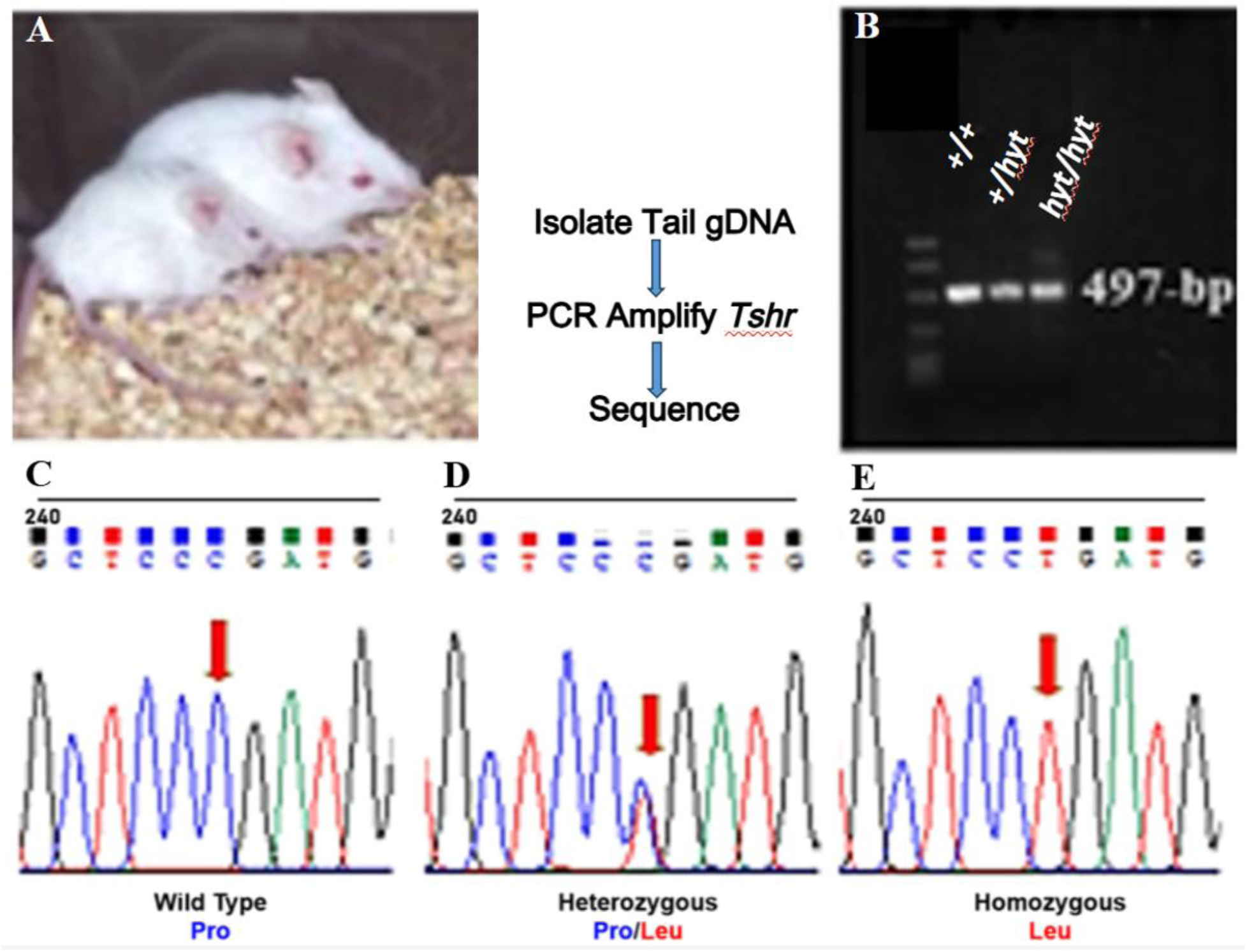
Genotype characterization of wild type, heterozygous, and mutant Tshr^hyt^ mice. (A) Small, homozygous (hyt/hyt) mouse compared to heterozygous (+/hyt) sibling littermate. (B) Tail tip genomic DNA of wild type, heterozygous, and homozygous mice produced 497bp PCR amplicons; (C) Dideoxy sequencing of PCR amplicons identified wild type (+/+), heterozygous (+/hyt) or homozygous genotype (hyt/hyt) for Pro556Leu in mutants.

### Strategic breeding of Tshr^hyt^ mutants and inheritance of circling behavior

We employed sibling-pair modeling (SPM) strategy as an initial step to identify genetic transmission of circling behavior in Tshr*^hyt^* mutant. This method utilizes groups of related individuals with disease phenotypes and examines the frequencies with which specific identity by descent (IBD) configurations and candidate disease susceptibility loci. Sib-pair analysis reflects the idea that, in the presence of linkage, siblings who share more alleles at the marker locus should tend to be concordant for the disease [19]. SPM is an excellent tool for genetic analysis that requires no prior knowledge about the mode of inheritance, penetrance, or disease allele frequency and is considered model-free or a non-parametric method of linkage analysis. Five independent breeder pairs (Families I-V) were established initially to study the inheritance profiles of circling trait in mutant Tshr*^hyt^* strain. Amongst all Families, a total of 676 mice were produced, which included 76 circling mice. As the scope of the work presented here is limited, selected pedigrees are presented below that identifies the transmission and inheritance of the circling trait in mutants.

The *hyt* allele is transmitted in a clear, predictable, unambiguous, Mendelian fashion, with unmistakable confirmation of systemic hypothyroidism and dwarflike phenotype of early postnatal periods [2, 20, 21]. Because random, spontaneous circling behavior occurs in counterclockwise and clockwise directions among a subset of homozygous (*hyt/hyt*) mice, we assigned nomenclature of the circling trait to two locus epistasis framework, carrying at least two recessive alleles for directionality: *c₁* conferring counterclockwise circling, and *c₂* conferring clockwise circling; *C* was assigned as the dominant wildtype, normal allele. This two-locus epistasis framework explains how both circling directions can segregate within the same sibship, even when parents are phenotypically normal carriers. The notation (*Cc_1_ c_2_* or *C₁c₁ / C₂c₂)* clarifies that the genotype involves heterozygosity at two loci. Going forward, this served as our interpretive framework for pedigree analysis of parental genotypes, offspring, and inheritance of directional circling traits. Specifics of the nomenclature are outlined in Table I.

Under this model, affected individuals are homozygous for one of the recessive alleles (*c₁c₁* or *c₂c₂*), unaffected carriers are ***Cc₁*** or ***Cc₂***; certain cases strongly suggest the animal to be double-heterozygotes (*Cc₁c₂,* below), which enables transmission of both affected classes in the same sibship. The absence of affected parents producing unaffected offspring that would contradict the model supports autosomal, recessive, multiple allele inheritance for circling direction within a pedigree.

### Segregation of circling behavior in selected pedigrees

In Pedigree 1 (Fig 2), both counterclockwise and clockwise circlers were observed among affected males and females (denoted by red and blue symbols, respectively). Our observations reveal the distribution of affected individuals across both sexes and multiple branches of Families and suggest that inheritance of the circling trait is autosomal recessive. Analysis of multigenerational pedigrees to determine the inheritance pattern of circling trait reveals that affected progeny appeared in multiple branches despite unaffected parents in the P and F₁ generations, indicating a recessive component for circlers (Table 1). The circling phenotype occurred in both sexes with comparable frequency (Fig 2) arguing against sex-linked transmission. Notably, in the F_II_→F_III_ transition, individual non-circling 184B produced offspring that included both clockwise and counterclockwise circlers when mated to a clockwise male (149), while other sibships in the same generation produced only one direction of circlers or remained unaffected. Indeed, parental 184B would require that animal to be *Cc₁c₂,* which enables transmission of both affected classes (counterclockwise, clockwise) in the same sibship.

**Fig 2.**
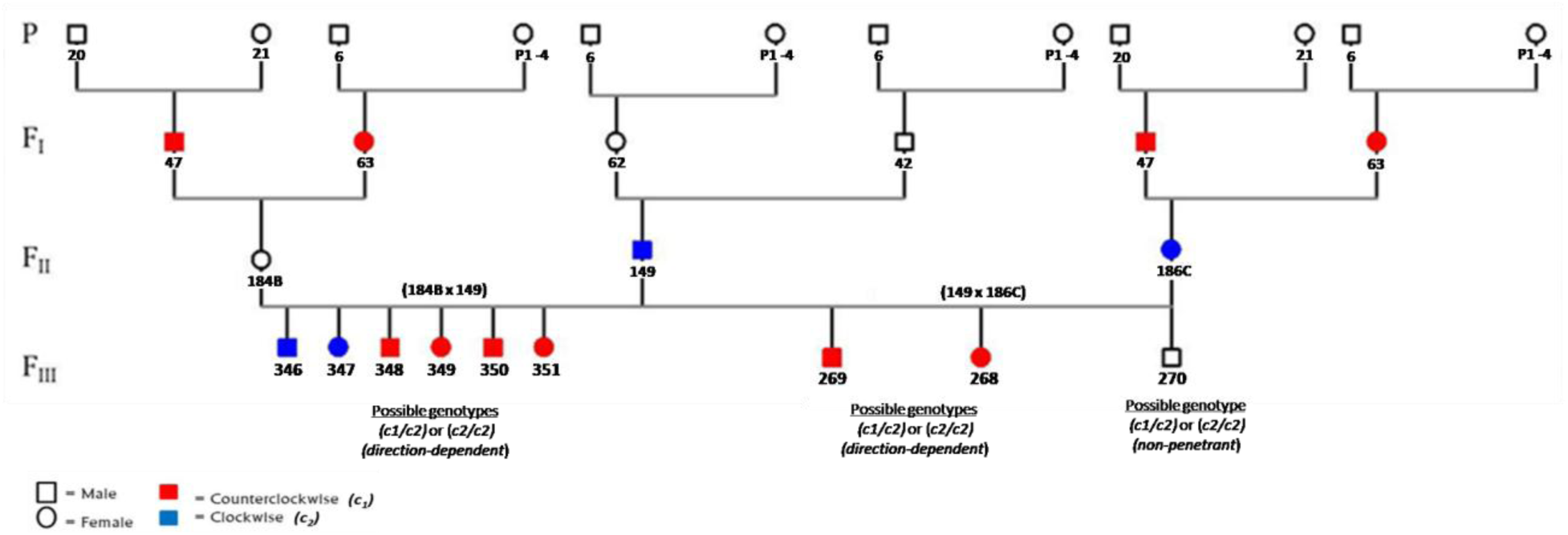
Pedigree 1: Analysis of circling inheritance across three generations. Three generation pedigree illustrating inheritance of direction-specific circling trait. Open squares and circles denote males and females, respectively. Filled red symbols denote counterclockwise circlers (genotype *c₁c₁*), and filled blue symbols represent clockwise circler (genotype *c₂c₂*). Unaffected individuals (open symbols) are phenotypically normal but include obligate carriers based on their offspring. The P generation consists of unaffected parents who produce affected F₁ offspring, consistent with a recessive mode of inheritance. In the F_II_ generation, individual 184B produces both counterclockwise and clockwise circling offspring when crossed with the clockwise circling male 149, indicating that 184B carries both recessive alleles (*Cc₁c₂*). Inheritance profile of matings between counterclockwise (47 (*c₁c₁*) x 63 (*c₁c₁*) and clockwise 149 (*c₂c₂*) x186C (*c₂c₂*) circlers circlers demonstrate segregation under a two-locus epistatic hierarchy (*C > c_1_ > c₂*). In both the 184B × 149 and 149 × 186C matings, animal 149 is *c₂c₂*, and counterclockwise offspring require transmission of a *c₁* allele from the mating partner. Segregation therefore constrains both 184B and 186C to *c₁c₂* genotypes despite misleading parental phenotypes. Such analyses likely correlate with the mating of 47 × 63 in the earlier generation. These results demonstrate epistatic dominance between recessive alleles at two loci rather than simple single-locus control or direction switching. This interpretation supports a two-locus model in which *c₁* exerts dominant influence over c₂, consistent with the predominance of counterclockwise circling among compound homozygotes and the occasional non-circling individuals that reflect incomplete penetrance within this framework.

**Table 1.** Allelic nomenclature for Tshr^hyt^ non-circling, circling traits.

| **(*Cc*) system for hypothesized loci, (abbreviated genotypes)** | **Meaning** |
|---|---|
| ***C*** | **Dominant alleles (*C<sub>1</sub>* and *C<sub>2</sub>*)--no circling** |
| ***c<sub>1</sub>*** | **Recessive allele--counterclockwise** |
| ***c<sub>2</sub>*** | **Recessive allele--clockwise** |
| ***Cc<sub>1</sub>*** | **Carrier of *c<sub>1</sub>*** |
| ***Cc<sub>2</sub>*** | **Carrier of *c<sub>2</sub>*** |
| ***Cc<sub>1</sub> c<sub>2</sub>*** | **Double heterozygote (carrier of both alleles (*C<sub>1</sub>c<sub>1</sub> / C<sub>2</sub>c<sub>2</sub>*)** |
| ***c<sub>1</sub> c<sub>1</sub>*** | **Counterclockwise (affected)** |
| ***c<sub>2</sub> c<sub>2</sub>*** | **Clockwise (affected)** |
| ***c<sub>1</sub> c<sub>2</sub>*** | **Compound heterozygote** |

Analysis of the circling within Pedigree 1 is most parsimoniously explained by a two-locus epistatic model with multiple alleles that differ in both dominance and directional effect. We define this locus as having an allelic series consisting of a dominant non-circling allele (*C*) and two recessive circling alleles (*c_1_* and *c_2_*) that encode counterclockwise and clockwise circling trait respectively, with the dominance hierarchy: *C* > *c_1_* > *c_2_*.

A potential point of clarification arises from mating 184B to animal 149 (genotype *c_2_/c_2_*), which produces both clockwise and counterclockwise offspring. This outcome does not require more than one locus, nor does it imply that 184B carries three alleles. Because animal 149 can contribute only to the *c_2_* allele, the presence of counterclockwise offspring requires transmission of *c_1_* from 184B, while clockwise offspring must result from transmission of *c_2_*. Thus, segregation analysis uniquely constrains the genotype of 184B to be (*c_1_/c_2_*). Although 184B was initially classified as phenotypically non-circlers, phenotype alone cannot distinguish (*C/c_2_*) from (*c_1_/c_2_*), given what is likely variable expressivity and incomplete penetrance of circling behavior. The production of both counterclockwise and clockwise offspring from female 184B therefore reflects hidden heterozygosity across two interacting loci rather than a single-locus allelic series. Going forward, analysis of Pedigree 1 thus elucidates genotype–phenotype relationships within the two-locus framework. In this vein, we further refined our model to interpret inheritance of the circlers trait (Table 2).

**Table 2.** Hierarchical allelic relationships and circling direction.

| **Locus 1<br>*(C<sub>1</sub>/c<sub>1</sub>)*** | **Locus 2<br>(*C<sub>2</sub>/c<sub>2</sub>*)** | **Predicted<br>Genotype** | **Expected Phenotype** | **Penetrance/Notes** |
|---|---|---|---|---|
| ***C<sub>1</sub>/C<sub>1</sub><br>or C<sub>1</sub>/c<sub>1</sub>*** | any | *C<sub>1</sub>* dominant | Non-circler | Complete penetrance |
| ***c<sub>1</sub>/c<sub>1</sub>*** | *C<sub>2</sub>/C<sub>2</sub>*<br>or *C<sub>2</sub>/c<sub>2</sub>* | *c<sub>1</sub>* homozygous | Counterclockwise circling | High penetrance |
| ***C<sub>1</sub>/c<sub>1</sub>*** | *c<sub>2</sub>/c<sub>2</sub>* | *C<sub>1</sub>* dominant | Non-circler | Complete penetrance |
| ***c<sub>1</sub>/c<sub>2</sub>*** | — | Compound<br>heterozygote | Variable<br>(counterclockwise > clockwise) | Incomplete/Reduced penetrance |
| ***C<sub>2</sub>/C<sub>2</sub>*<br>or *C<sub>2</sub>/c<sub>2</sub>*** | *c<sub>2</sub>/c<sub>2</sub>* | *c<sub>2</sub>* homozygous | Clockwise circling | High penetrance |
| ***C<sub>1</sub>/C<sub>2</sub>*** | — | Double dominant | Non-circler | Complete penetrance |

Table 2 summarizes predicted genotype–phenotype relationships under the two-locus epistatic hierarchy (*C₁ > c₁ > C₂ > c₂*). Each locus contributes independently to circling direction, with c₁ producing counterclockwise circling and c₂ producing clockwise circling. Compound *c₁/c₂* genotypes exhibit variable expressivity or incomplete penetrance, while dominant alleles (*C₁, C₂*) suppress circling behavior. The table integrates segregation data from Pedigree 1 and Pedigree 2 to illustrate multilocus inheritance and penetrance variability. Blank cells under Locus 2 (*C₂/c₂*) denote genotype combinations in which the allelic state at Locus 1 (*C₁/c₁*) alone determines the phenotype; the dominant *C₁* allele fully masks contributions from Locus 2, making its genotype non-informative for circling direction.

The 149 × 186C mating, where both parents were phenotypically clockwise circlers, produced counterclockwise offspring (Fig 2). Although paradoxical in nature, this result confirms assignment of the genotype—independent of phenotype for 186C is the most conservative approach to understand inheritance of circling genotypes. Because animal 149 is fixed as (*c_2_c_2_*), the presence of counterclockwise progeny requires transmission of a *c_1_* allele from 186C. Thus, despite her clockwise phenotype, 186C is deduced as genotypically (*c_1_c_2_*) indicating incomplete phenotypic penetrance or variability in directional expression. This segregation pattern is fully consistent with a two-locus epistatic hierarchy (*C > c_1_ > c_2_*) and does not require direction-specific loci or parent-of-origin effects. Collectively, the 184B × 149 and 149 × 186C matings of Pedigree 1 provide convergent evidence that the circling trait segregates under multilocus control with epistatic dominance of *c_1_ > c_2._* In both crosses, animal 149 is fixed as *c_2_/c_2_*, and the appearance of counterclockwise offspring therefore requires transmission of a *c_1_* allele from the mating partner. In the 184B × 149 cross, the production of both clockwise and counterclockwise offspring constrains 184B to be *c_1_c_2_*, despite its non-circler phenotype. Thus, in both cases, segregation analysis reveals hidden heterozygosity for *c_1_* that is not reliably inferred from phenotype alone, further emphasizing a two-locus epistatic hierarchy (*C > c_1_ > c_2_*), in which circling direction reflects locus interaction rather than simple allele dominance. Offspring of 149 × 186C parents can only inherit *c_1_/c_2_* or *c_2_/c_2_* genotypes. Thus, while siblings 268 and 269 exhibit circling behavior consistent with these genotypes, the non-circling sibling 270 cannot reflect inheritance of a dominant, normal allele. Instead, 270 is inferred to carry a *circling genotype* that is not phenotypically expressed (obligate carrier), consistent with incomplete penetrance or variable expressivity observed in this pedigree. Importantly, because neither parent carries the dominant *C* allele, phenotypic absence of circling in individual 270 cannot be interpreted as genetic absence of the circling allele. Thus, the most likely genotype given the pedigree logic: 270 is most conservatively scored as (*c_1_/c_2_*) with incomplete penetrance, because *c_1_* is already known to show variable expression in heterozygotes (i.e. *c_1_/c_2_*) 184B, 186C parentals.

In Pedigree 2 (Fig 3), affected individuals were confined to a single sibship in generation F_IV_, with 356 and 357 exhibited clockwise circling. Previous generations (P–F_III_) were phenotypically normal, and the parents (201, 202) of circlers were unaffected. The appearance of two affected siblings (356, 357) among numerous unaffected siblings, together with balanced sex distribution of unaffected relatives, is most consistent with autosomal recessive inheritance at the *c₂* locus within a two-locus epistatic framework. Thus, the affected sibs are inferred to be (*c₂c₂*), and both parents (201 x 202) are obligate heterozygous carriers (*Cc₂ × Cc₂*) of a circling allele, consistent with autosomal recessive inheritance. Circling offspring represent homozygosity for the recessive allele(s), whereas non-circler siblings may be either carriers or non-carriers.

**Fig 3.**
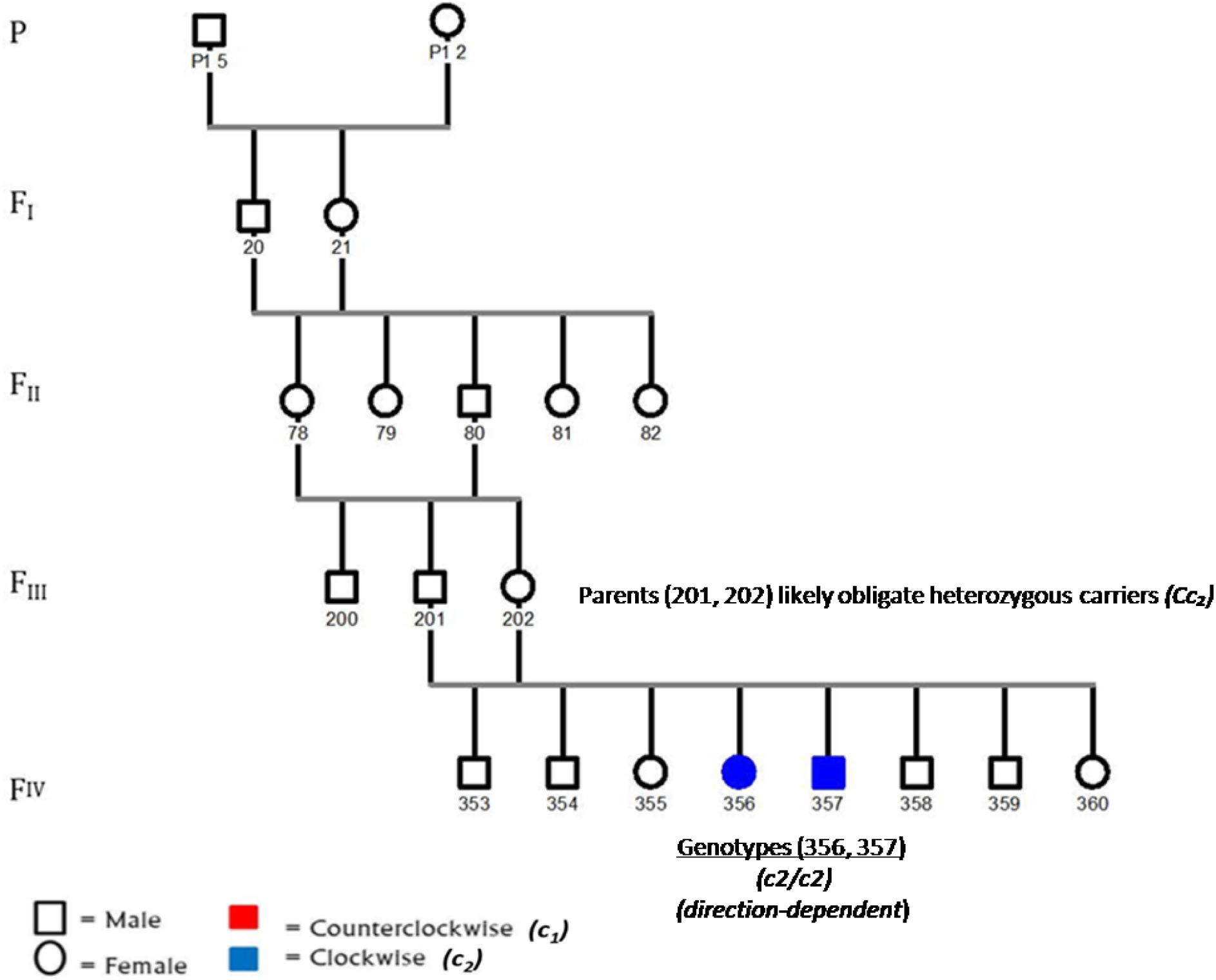
Pedigree 2, illustrating inheritance of clockwise circling trait across four generations. In generations of P through F_III_, all individuals are phenotypically normal. In generation F_IV_, two siblings (356 and 357) exhibit clockwise circling despite both parents being unaffected. The appearance of affected offspring from unaffected parents, combined with equal distribution across sexes and absence of affected individuals in earlier generations, supports an autosomal recessive mode of inheritance for clockwise circling trait. Under the two-locus epistatic model, affected individuals are homozygous for a recessive allele at the second locus *(c₂c₂),* while both parents are obligate heterozygous carriers *(Cc₂).* The pattern is consistent with segregation at the *c₂* locus within the broader hierarchy, *(C > c_1_ > c₂)* producing clockwise circling when *c₂* is homozygous and c₁ is absent.

Collectively, in Pedigrees 1 and 2, the unaffected parents producing affected offspring require carrier status for the relevant recessive allele(s) for circling trait. For Pedigree 1, the coexistence of *c₁* and *c₂* class progeny in the 184B × 149 cross implies that 184B carries both recessives (*Cc₁c₂*) while 149 is (*c₂c₂*); this cross is expected to yield a mixture of (*c₂c₂*) (clockwise), (*c₁c₁*) (counterclockwise), and unaffected (*Cc₂*) offspring, depending on gametic phase if *c₁* and *c₂* reside at distinct loci. The observed mixture of clockwise and counterclockwise offspring from phenotypically non-circling parents therefore supports segregation under a two-locus epistatic hierarchy rather than a single-locus allelic series. For Pedigree 2, the appearance of clockwise circlers among otherwise normal siblings is consistent with homozygosity for c₂ at the second locus (c₂c₂), while both parents are heterozygous (*C₂c₂*). The expected segregation ratio under this model predicts approximately 25 % affected (c₂c₂), 50 % carriers (*C₂c₂*), and 25 % wild-type (*C₂C₂*), which is compatible with two affected individuals in a large sibship given binomial sampling. Together, these pedigrees demonstrate that circling direction and penetrance arise from multilocus interactions, with c₁ and c₂ acting as recessive alleles at distinct loci whose epistatic relationship determines directionality.

Pedigree 3 (Fig 4) illustrates inheritance of circling behavior under a two-locus epistatic model in a homozygous (*hyt/hyt*) mating between a male counterclockwise (*c_1_c_1_*) and female clockwise (*c_2_c_2_*) circling pair. Continuous monitoring of homozygous (*hyt/hyt)* progeny across their lifespan did not identify any circling behavior, indicating that compound heterozygosity (*c₁/c₂*) does not produce a circling phenotype. This outcome supports the interpretation that *c₁* and *c₂* act at distinct loci whose recessive homozygosity is required for directional circling. In full siblings [244 counterclockwise (*c_1_c_1_*) and 245 clockwise (*c_2_c_2_*)], with unaffected parents (79 x 80, sib-pair mating), is consistent with segregation at two recessive loci rather than a single allelic series. Both parents must therefore be heterozygous carriers at each locus (*C₁c₁ × C₂c₂*), enabling transmission of either recessive allele to their offspring.

**Fig 4.**
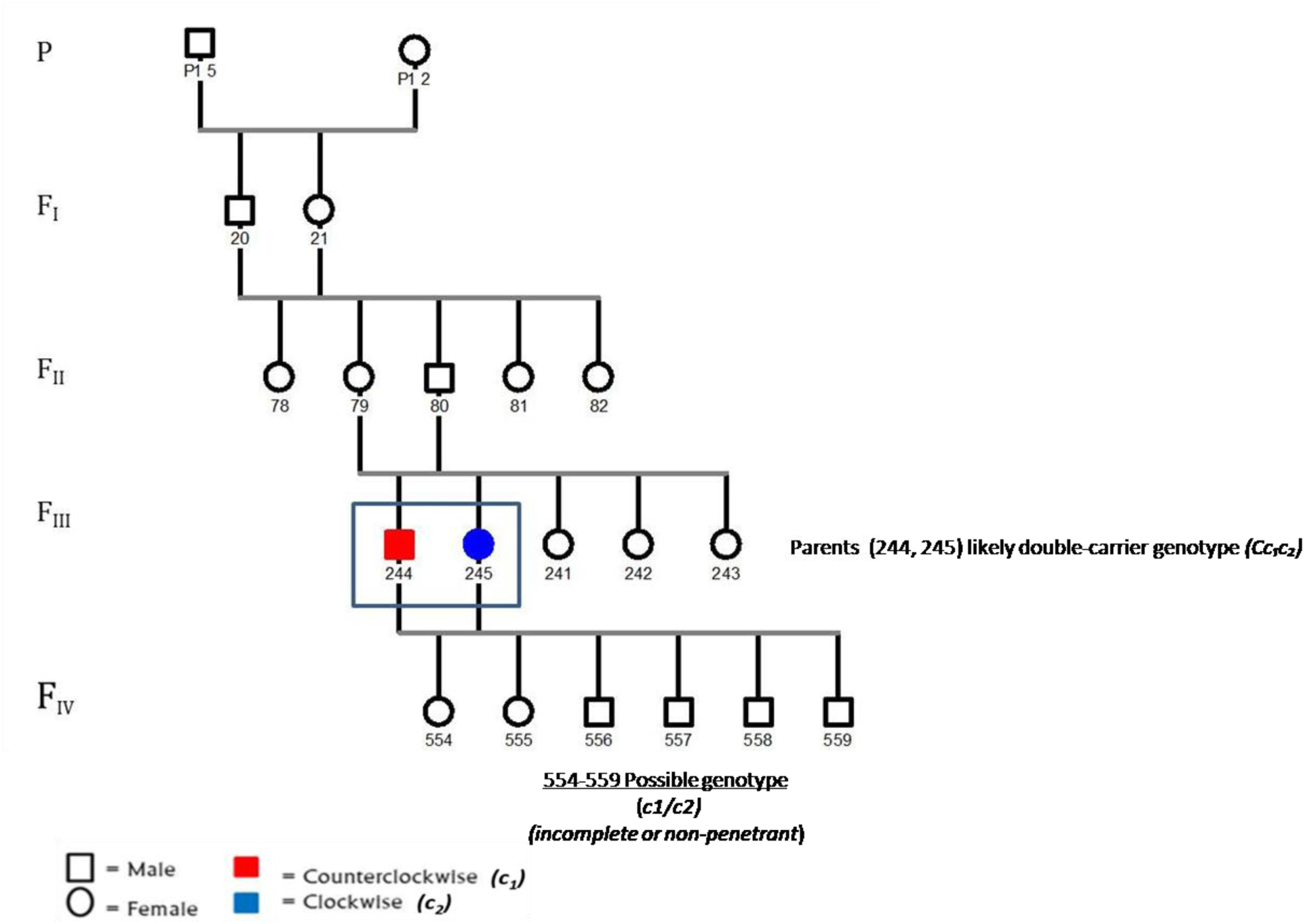
Pedigree 3, illustrating two-locus epistatic inheritance of direction-specific circling behavior in homozygous (*hyt/hyt*) mice. Generations P through F_II_ are phenotypically normal. In generation FIII, two affected siblings appear: individual 244 (counterclockwise; *c₁/c*₁) and individual 245 (clockwise; *c₂/c₂*). Their unaffected parents require a double-carrier genotype *(C₁c₁ × C₂c₂)*, supporting multilocus recessive inheritance with distinct alleles governing circling direction. The mating between 244 and 245 is genetically informative because each parent transmits only its respective recessive allele (244 → *c₁*; 245 → *c₂*), producing offspring that are uniformly compound heterozygotes (*c₁/c₂*). This cross provides a direct test of epistatic interaction between loci controlling circling direction, assessing whether c₁ and c₂ act through shared loss - of-function pathways, exhibit dominance or epistasis in determining direction, or complement to yield a restored wild-type phenotype. The 244 × 245 sib-pair mating thus represents a key experimental cross for dissecting functional relationships between loci governing circling behavior.

The mating between the two affected siblings (244 × 245) is genetically informative because each parent can transmit only its respective recessive allele (244 → *c₁*; 245 → *c₂*), resulting in offspring that are uniformly compound heterozygotes (*c₁c₂*). This cross provides a unique test of epistatic interaction between loci governing circling direction: the compound genotype will reveal whether *c₁* and *c₂* act through shared loss-of-function pathways, exhibit epistasis in specifying direction, or complement to yield a restored wild-type phenotype. Thus, the 244 × 245 cross represents a critical genetic probe into the functional relationship between loci controlling circling behavior.

Although both parentals (244 × 245) express circling behavior, the 244 × 245 sibship does not contradict the proposed two-locus model. The absence of circling among their progeny is fully consistent with the expectation that compound heterozygotes (*c₁/c₂*) do not exhibit directional circling. This outcome supports the interpretation that *c₁* and *c₂* act at distinct loci whose recessive homozygosity is required for expression of circling behavior. The 244 × 245 cross therefore provides functional evidence for epistatic interaction between loci governing circling direction, demonstrating that heteroallelic combinations (*c₁/c₂*) restore a non-circling phenotype rather than producing intermediate or mixed directional behavior. These findings reinforce the multilocus recessive inheritance model and highlight the complementary relationship between *c₁* and *c₂* in determining circling directionality.

### Rare occurrence of circling behavior in heterozygous (*hyt/+*) Thsr*^hyt^* mice

In our hands, of the seventy-six (76) circlers produced amongst breeders in Families I-IV, we identified two female Tshr*^hyt^* heterozygotes [(+*/hyt*), HW2 and HW4] exhibit spontaneous counterclockwise and clockwise circling behavior (Pedigree 4, Fig 5A,B), a finding that contrasts the previous observation of circling behavior exclusively in Tshr*^hyt^* homozygotes (*hyt/hyt*) [5]. Interestingly, HW2 and HW4 mice (Fig 5A) were somatically identical to Tshr^wild^ mice in size and growth, exhibiting late-onset circling (HW2, 245 days PN; HW4, 247 days PN) notably reduced rpm when compared to homozygous mutant circlers.

**Fig 5.**
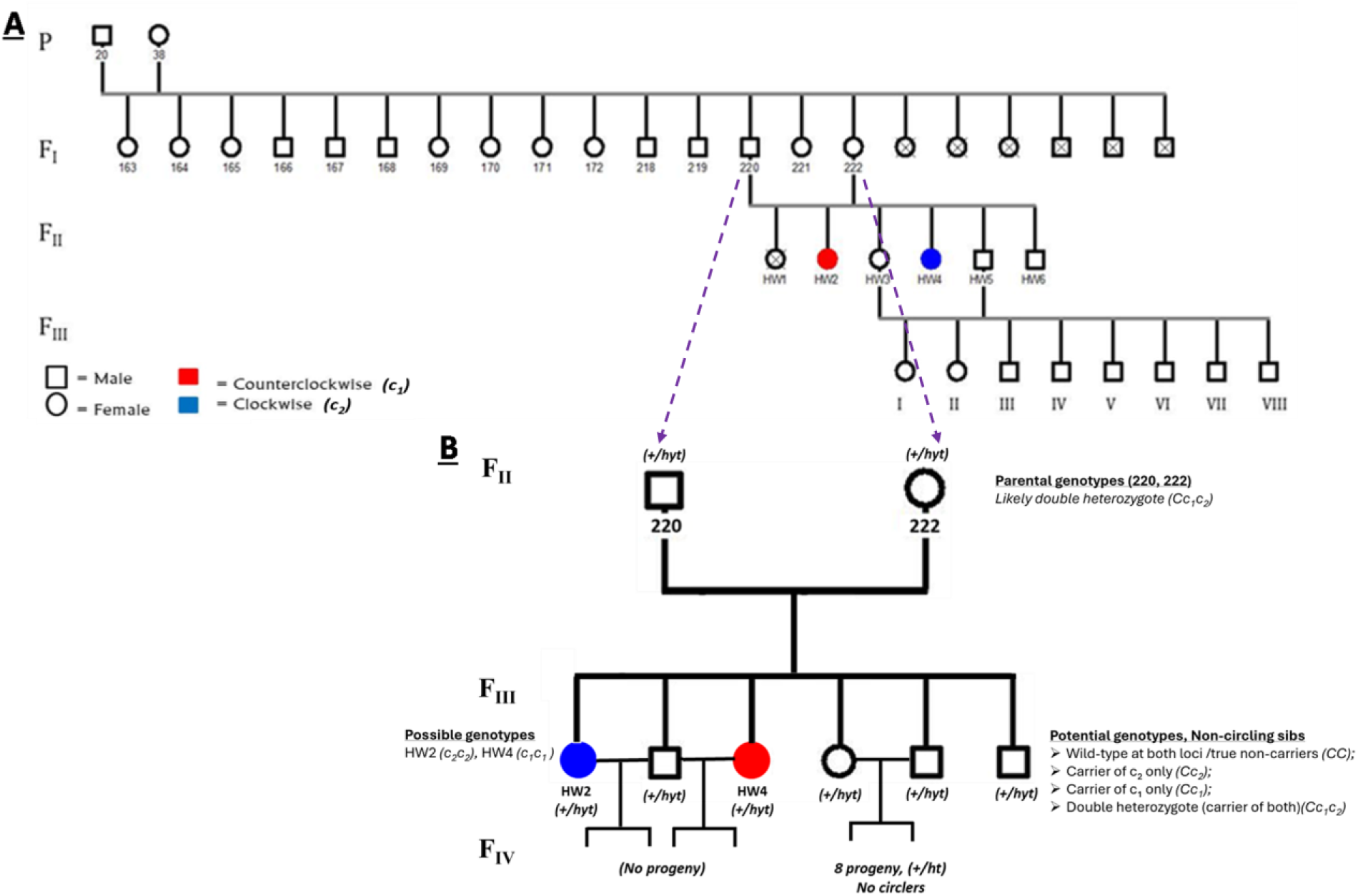
Pedigree illustrating autosomal recessive inheritance of direction-specific circling phenotype in heterozygous (*+/hyt*) Tshr*^hyt^* mice. (5A), All individuals in generations P through F_II_ are phenotypically normal. In generation FIII, two affected full siblings are observed: HW2 (counterclockwise) and HW4 (clockwise). Their unaffected parents and siblings indicate a recessive mode of inheritance, while the presence of two different circling phenotypes within the same sibship supports segregation at two recessive loci rather than a single gene with multiple alleles. (5B), Under this two-locus model, homozygosity for the recessive allele c₁ produces counterclockwise circlers (*c₁c₁*), and homozygosity for the recessive allele c₂ produces clockwise circlers (*c₂c₂*). The parents must therefore be double heterozygotes (*C₁c₁ / C₂c₂*), remaining phenotypically normal due to the presence of dominant *C* alleles at both loci. The absence of affected individuals in subsequent generations (F_IV_) reflects transmission of at least one wildtype allele (*C*) from the unaffected mates. Repeated attempts of sib-pair mating of HW2 and HW4 were unsuccessful, perhaps related to reduced fertility potentially related to age or secondary effects of the circling trait. Each parent is double heterozygous (*C₁c₁ / C₂c₂*), producing four gamete types (*C₁C₂, C₁c₂, c₁C₂, c₁c₂*). Offspring genotypes segregate into distinct phenotypic classes: counterclockwise circling (*c₁c₁ / C₂C₂*; HW2), clockwise circling (*C₁C₁ / c₂c₂*; HW4), non-circling carriers (*C₁– / C₂–*), and compound homozygotes (*c₁c₁ / c₂c₂*). This two-locus epistatic model demonstrates independent recessive inheritance of opposing circling directions, distinguishing it from a single-gene multiple-allele system. Finally, sib pair mating amongst siblings of HW2 and HW4 were fertile but failed to produce circling progeny amongst (*+/hyt*) offspring, consistent with inheritance requiring homozygosity at either recessive locus.

Despite the rare appearance of circlers in HW2 and HW4 heterozygotes (*+/hyt*), inheritance of the circling trait inheritance is consistent with our working genotypic hierarchy (*C>c_1_>c_2_*). Emergence of HW2 and HW4 from unaffected parents supports a two-locus recessive inheritance model in which recessive alleles *c₁* and *c₂* act through distinct pathways that converge on a shared behavioral output. The presence of both circling phenotypes within the same sibship indicates that the parents (220 × 222; Fig 5B) must carry both recessive alleles and are therefore genotypically double heterozygous (*C₁c₁ / C₂c₂*) while remaining phenotypically normal. All unaffected siblings in F_III_ and all descendants in F_IV_ are consistent with inheriting at least one copy of the dominant *C* allele at each locus. These observations provide strong evidence that circling behavior occurs under *Tshr* heterozygosity (+/*hyt*), where variable penetrance among these individuals accounts for phenotypic non-expression without invoking dominance or additional loci (see S1 Fig.1 for additional pedigree profiles).

The finding that circling in Tshr*^hyt^* mutants predominates in homozygotes when compared to heterozygotes (i.e., *hyt/hyt > +/hyt*) indicates that expression of the circling phenotype is modulated by *Tshr* genotype. Within the two-locus framework, circling behavior arises when recessive alleles *c₁* and *c₂* are homozygous, and its penetrance is further influenced by thyroid receptor signaling status. Individuals that are wild-type *Tshr (+/+)* represent a non-permissive background in which epistatic interactions between *c₁* and *c₂* are suppressed. In contrast, Tshr*^hyt^* heterozygotes (*+/hyt*) exhibit variable penetrance, suggesting that partial loss of TSHR function sensitizes neural circuits to the combined effects of *c₁* and *c₂*. Thus, *Tshr* zygosity modulates the expression threshold of the two-locus epistatic system, linking endocrine signaling to the genetic control of direction-specific circling behavior.

**Table 4.** Punnett square of two-locus circling trait inheritance with parental double heterozygosity (C₁c₁ / C₂c₂ x C₁c₁ / C₂c₂) in Tshr*^hyt^* heterozygous (*+/hyt*) mutants.

|  | ***C<sub>1</sub>C<sub>2</sub>*** | ***C<sub>1</sub>c<sub>2</sub>*** | ***c<sub>1</sub>C<sub>2</sub>*** | ***c<sub>1</sub>c<sub>2</sub>*** |
|---|---|---|---|---|
| ***C<sub>1</sub>C<sub>2</sub>*** | *C<sub>1</sub>C<sub>1</sub> / C<sub>2</sub>C<sub>2</sub>* → Non-circling | *C<sub>1</sub>C<sub>1</sub> / C<sub>2</sub>c<sub>2</sub>* → Non-circling | *C<sub>1</sub>c<sub>1</sub> / C<sub>2</sub>C<sub>2</sub>* → Non-circling | *C<sub>1</sub>c<sub>1</sub> / C<sub>2</sub>c<sub>2</sub>* → Non-circling |
| ***C<sub>1</sub>c<sub>2</sub>*** | *C<sub>1</sub>C<sub>1</sub> / C<sub>2</sub>c<sub>2</sub>* → Non-circling | *C<sub>1</sub>C<sub>1</sub> / c<sub>2</sub>c<sub>2</sub>* → Clockwise (HW4) | *C<sub>1</sub>c<sub>1</sub> / C<sub>2</sub>c<sub>2</sub>* → Non-circling | *C<sub>1</sub>c<sub>1</sub> / c<sub>2</sub>c<sub>2</sub>* → Clockwise (HW4) |
| ***c<sub>1</sub>C<sub>2</sub>*** | C<sub>1</sub>c<sub>1</sub> / C<sub>2</sub>C<sub>2</sub> → Non-circling | *C<sub>1</sub>c<sub>1</sub> / C<sub>2</sub>c<sub>2</sub>* → Non-circling | *c<sub>1</sub>c<sub>1</sub>* / C<sub>2</sub>C<sub>2</sub> → Counterclockwise (HW2) | *c<sub>1</sub>c<sub>1</sub> / C<sub>2</sub>c<sub>2</sub>* → Counterclockwise (HW2) |
| ***c<sub>1</sub>c<sub>2</sub>*** | *C<sub>1</sub>c<sub>1</sub> / C<sub>2</sub>c<sub>2</sub>* → Non-circling | *C<sub>1</sub>c<sub>1</sub> / c<sub>2</sub>c<sub>2</sub>* → Clockwise (HW4) | *c<sub>1</sub>c<sub>1</sub> / C<sub>2</sub>c<sub>2</sub>* → Counterclockwise (HW2) | *c<sub>1</sub>c<sub>1</sub> / c<sub>2</sub>c<sub>2</sub>* → Compound homozygote |

Although the Punnett square predicts distinct phenotypes for each genotype, occasional non-circling individuals among expected circlers (*c₁c₁ / C₂C₂ or C₁C₁ / c₂c₂*) indicates incomplete penetrance—where the recessive genotype fails to manifest its behavioral trait. This variability likely reflects modifier effects or threshold sensitivity that could be impacted by either epistatic dynamics or genetic heterogeneity, which may influence the motor circuitry rather than genotypic error. We note that the compound homozygote genotype (*c₁c₁ / c₂c₂*) could represent an epistatic interaction between loci. Hypothetically, simultaneous recessivity at both loci may disrupt circling directional bias, yielding a non-circling phenotype through mutual suppression. Genotype-phenotype inconsistencies suggest that epistatic interactions and compensatory neural mechanisms can suppress phenotypic expression despite full recessivity at both loci. Thus, non-circling outcomes arise from two distinct mechanisms—stochastic penetrance failure in single-locus recessives and epistatic masking in double homozygotes.

### Occurrence and Circling Direction in Male and Female Mutants

Breeding of the Tshr*^hyt^* across Families I-V produced a total of 74 homozygote (*hyt/hyt*) mice and 2 heterozygote (*hyt/+*) mice, with counterclockwise (43 mice; 56.6%) and clockwise (33 mice; 43.4%) directions, consisting of 36 males (47.4%) and 40 females (52.6%) (Table 5). These findings suggest a significant sex-dependent bias: males were more likely to circle clockwise (20/36; 55.6%) compared with females (13/40; 32.5%), whereas females showed a higher frequency of counterclockwise circling. Chi-square analysis indicated that the relationship between sex and circling direction was statistically meaningful (χ²(1) = 4.10, p ≈ 0.043), and the odds of clockwise circling was approximately 2.6-fold higher in males than females. These findings demonstrate a clear sex influence on the directional bias of circlers behavior, despite similar overall prevalence of the trait between sexes.

**Table 5.** Circling Directionality of Male-Female Tshr-hyt Mutants.

| **Sex** | **Counterclockwise** | **Clockwise** | **Total** |
|---|---|---|---|
| **Male** | 16 (21.1%) | 20 (26.3%) | 36 (47.4%) |
| **Female** | 21 (35.5%) | 13 (17.1%) | 40 (52.6%) |
| **Total** | 43 (56.6%) | 33 (43.4%) | 76 (100%) |

The age at onset of circling behavior revealed a striking concentration of cases during early adulthood (Fig 6A). Distribution for circlers (n = 58) is strongly concentrated in early life, with a prominent mode at 31–60 days and an interpolated median of ∼52 days (bootstrap 95% CI 44.5– 58.5%) (Fig 6A). Approximately 66% of cases occur by 60 days (Wilson 95% CI 52.7–76.4%), and 76% by 90 days (95% CI 63.5–85.0%), after which the incidence declines sharply. The mean onset is ∼74 days (bootstrap 95% CI 59.8–90.8%) with a large SD (∼60 days) and marked right skew, reflecting a long tail of infrequent late-onset cases (≥241 days; 5.2%, 95% CI ∼1.8–13.9%). These data indicate that circling behavior generally emerges early in life, with a strong peak during the juvenile–adolescent period (31–60 days), followed by a substantial decline in new onset after 90 days and only rare late onset cases thereafter. In many cases, circling behavior is exhibited as vigorous, continuous hyperactivity in males and females (S2 Video; S3 Video). Longitudinal assessment of circling frequency in eleven mice demonstrated a chronic, age-related increase in rotational behavior between 3 and 6 months of age (Fig 6B). Most mice displayed moderate increases (approximately +10 to +20 rpm), whereas a subset (notably mice #6, #9, and #10) exhibited marked acceleration, with increases exceeding +25–50 rpm. Only one mouse (#11) showed minimal change over time, suggesting an early behavioral plateau. Despite individual variability, the overall pattern reflects a robust upward shift in circling frequency, with group values rising from the ∼40 rpm range at 3M to ∼60 rpm range at 6M.

**Fig 6.**
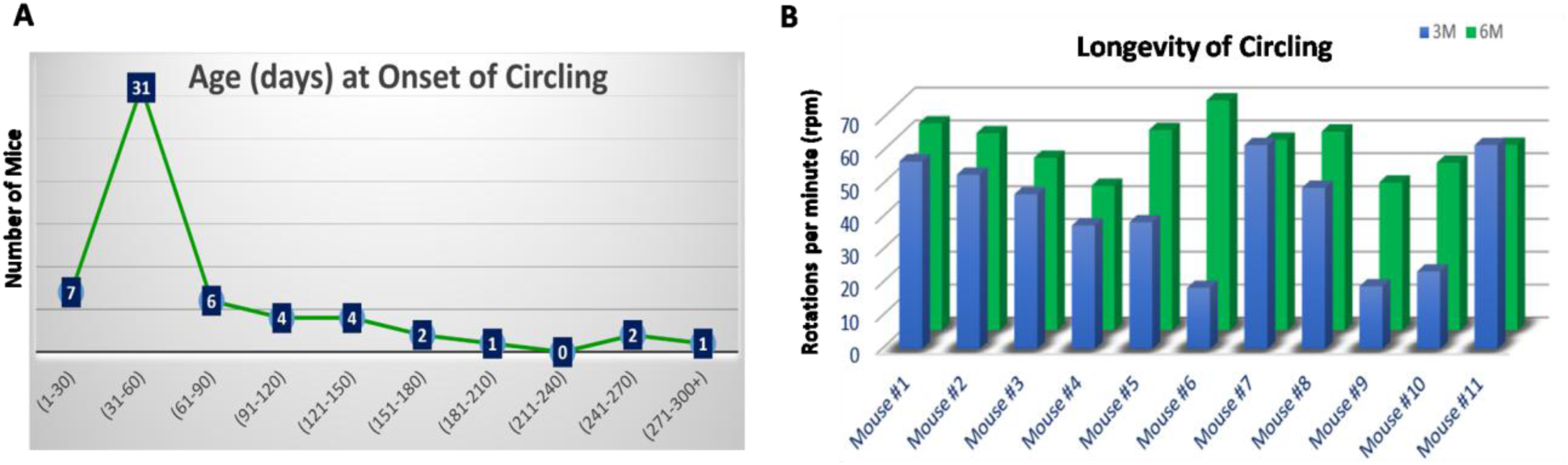
Age of initial circling behavior and longevity. (A), Distribution of age-onset of circlers behavior (n=58). The x-axis is divided into age intervals, and the numbers plotted above each point represent the count of mice whose circling behavior began within that interval. The highest incidence occurred between postnatal days 31–60 (31 mice). No new cases were detected between postnatal days 211–240, whereas occasional late-onset cases were observed between postnatal days 241–270 (two mice) and above postnatal day 300 (one mouse). (B), Longitudinal circler frequency is assessed in individual mice (n=11) at 3 months (blue) and 6 months (green) from the initial onset of circling behavior (rotations per minute, rpm; n=11). Mice predominantly exhibited higher circlers frequency with age-related progression. Each histogram time point reflects individual measurements per mouse.

### Tyrosine hydroxylase Expression in Non-circling and Circling homozygous Tshr-^hyt^ Mutants

Previous tyrosine hydroxylase (TH-ir) immunolocalization in SN and VTA circling homozygotes (*hyt/hyt*) revealed that approximately 40% fewer DANs existed in comparison to homozygous non-circling mice and euthyroid (phenotypically) wild type (Tshr^wild^) mice [5]. Our examination of SN/VTA regions of circling mice also revealed notable deficits of TH+-immunoreactivity when compared to non-circling mice (Fig 7A-D). Quantitative immunoblotting of TH levels of SN in circling and non-circlers homozygotes (*hyt/hyt*) revealed a striking 55.9% decrease (Fig 7E), which differs from the original Kincaid study that included quantitation of VTA TH+ staining. Additional investigations are necessary to elucidate both thyroidal and extrathyroidal factors that regulate TH expression and dopaminergic neuron homeostasis in circling Tshr*^hyt^* mutants.

**Fig 7.**
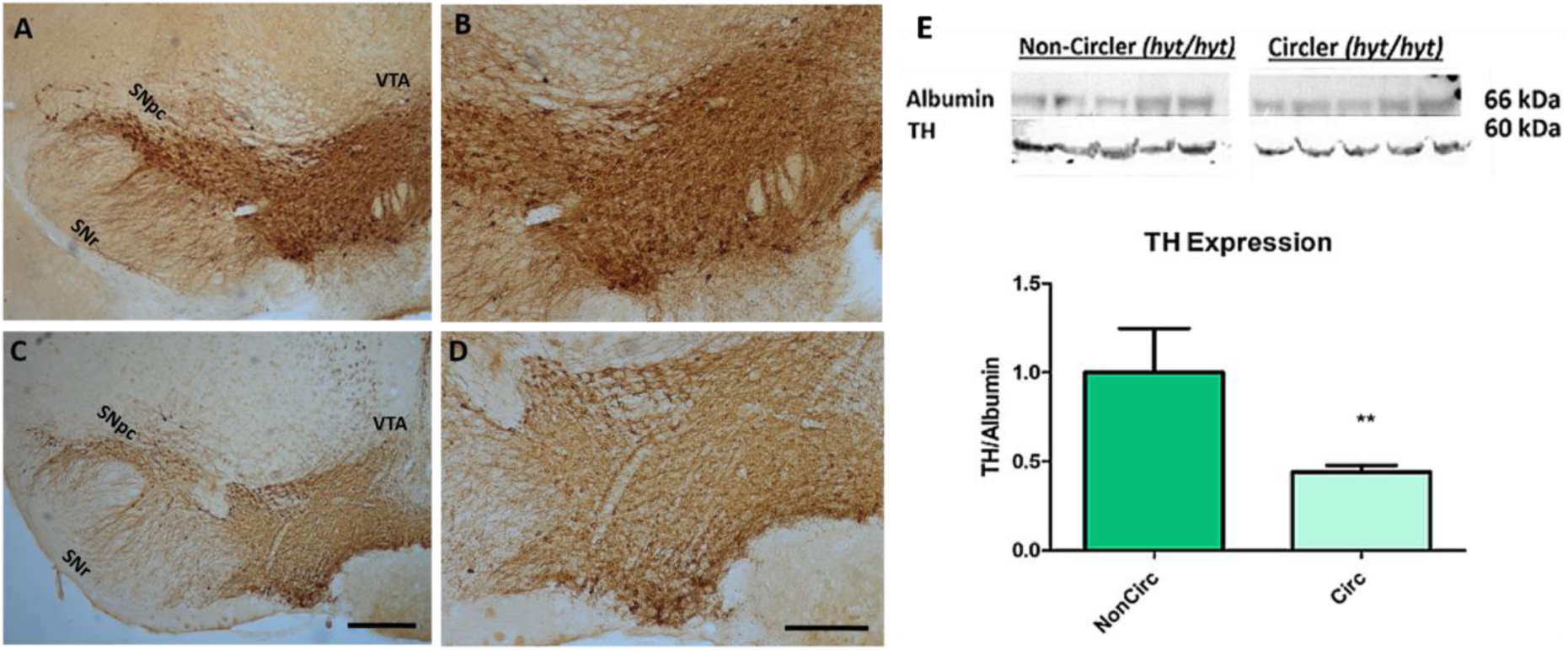
Tyrosine hydroxylase (TH) expression profiles in substantia nigra (SN) and ventral tegmental area (VTA) of non-circling and circling homozygous Tshr*^hyt^* mutants. Coronal sections of (A, B) wild-type (+/+) substantia nigra shows dense TH-positive bodies of the ventral tegmental area (VTA) and SNpc (pars compacta) with accompanied TH density and fibers branching into the SNr (reticulata); (B), higher magnification reveals neuron cell bodies of the SNc and VTA. Reduced TH-immunoreactivity is observed in SN and VTA of homozygous (*+/hyt*) circling SN and reduced branching in the SNr. (D), Higher magnification of circling substantia nigra shows qualitatively less intense soma and fibers harboring TH expression. (E), Representative immunoblot and quantification of TH expression in SN tissues of non-circler and circler homozygous Tshr^hyt^ mutants (n=5/group). Data represent means ± s.e.m., values normalized against albumin; student’s t test; **p< 0.01. Scale bars: A,C =1000 μm; B, D = 100 μm.

### Impact of L-DOPA intervention on circlers behavior

Compromised nigral TH expression and circling behavior in Tshr*^hyt^* mutants parallels other rodent models that exhibit rotational movement, asymmetric nigrostriatal architecture and DA regulation [22–25]. To investigate the putative relationship between TH deficits, circling behavior, and potential compromise of DA, Tshr*^hyt^* circling behavior was analyzed after mice were injected with saline or the DA precursor, L-dihydroxy phenylalanine (L-DOPA). In contrast to saline treatment of circling mice having a minimal effect, injection of L-DOPA reduced circling behavior to levels significantly below pre-injection baseline rpms (Fig 8A). Specifically, mice receiving 10 mg/kg L-DOPA exhibited a marked reduction in circlers frequency, in some cases dropping to near zero rpms within 30 minutes. 15 mg/kg L-DOPA exerted a similar but stronger effect, with mice exhibiting complete loss of circling behavior. After 25hr, L-DOPA had a diminishing effect, averaging ∼73% of original frequencies, with some mice registering in excess of their original values (Fig 8B). These findings demonstrate that circling in Tshr*^hyt/hyt^* mice is highly responsive to DA supplementation and suggests that this abnormality may be linked to DA dysregulation.

**Fig 8.**
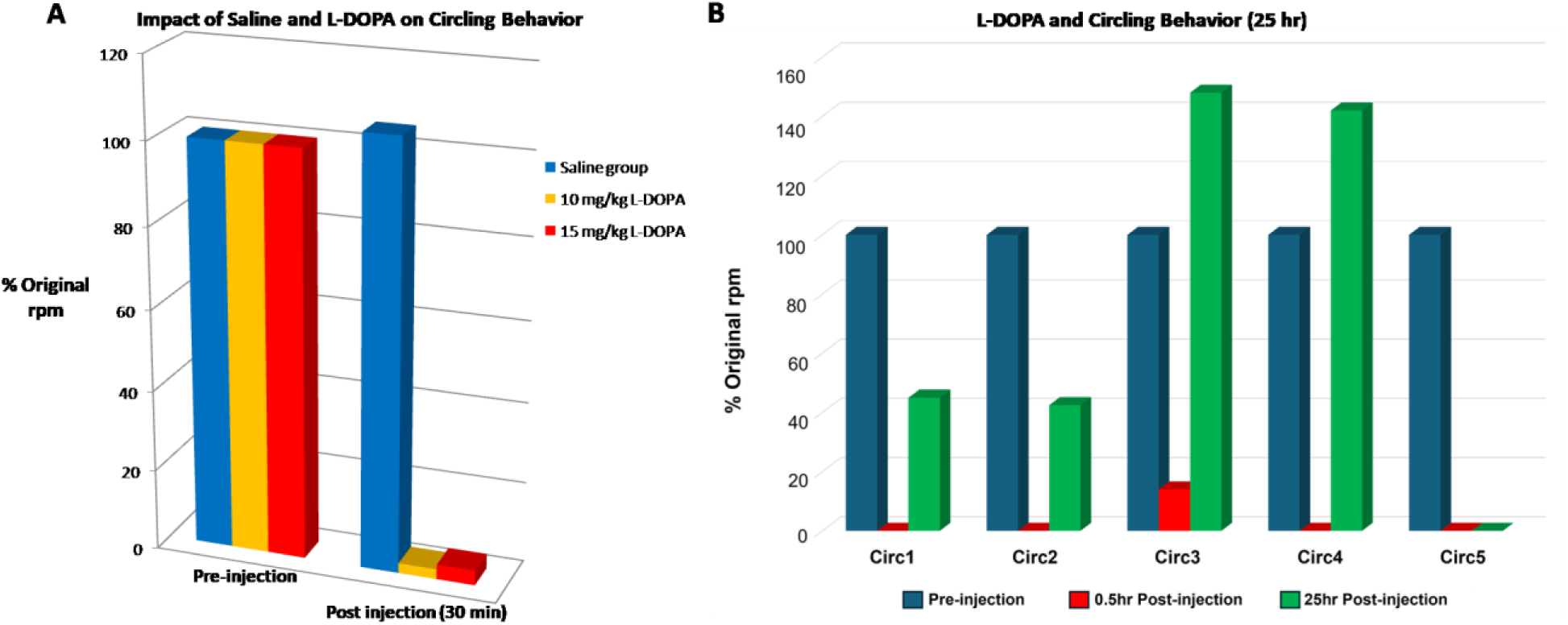
Response of Tshr*^hyt/hyt^* circling mutants to L-DOPA. Effect of saline and L-DOPA on circling frequency. (A) Circling frequencies (expressed as % of original baseline rpm) were measured in mice prior to injection of saline (blue histogram), 10 mg/kg L-DOPA (gold histogram), and 15 mg/kg L-DOPA (red histogram). At 30 minutes histograms reflect differences in circling frequencies: saline produced little effect, in contrast with L-DOPA demonstrating a dose-dependent attenuation of circling frequencies (n=3-/group). (B) Represents independent subjects tested for circling frequency with L-DOPA (10mg/kg) at 30 minutes (0.5 hr) and 25 hr post-administration.

### Gene expression profiles in SN tissues of non-circling and circling Tshr*^hyt^* homozygotes

TSHR is a Class A GPC hormone receptor that is expressed in various regions of the brain [11, 26]. While some evidence points to its localization in nigrostriatal and basal ganglia[27], definitive evidence of its function in dopaminergic tissues is undetermined. At the plasma membrane, TSHR receptors are cleaved by the metalloproteinase ADAM-10, which generates various membrane receptor forms and ectodomain shedding [8, 28]. Class A orphan receptor GPR37 (PAEL) is expressed abundantly in the brain [29–32] and undergoes ADAM10-mediated ectodomain cleavage [33]. GPR37 plays pluripotent roles in DAN protection and dopamine uptake [29, 30, 34–37], and misfolding of GPR37 leads to endoplasmic reticulum stress and inflammatory pathogenesis [38]. In PD patients, GPR37 is elevated in the SN, and its cleaved ectodomain peptides are increased in cerebrospinal fluid [32]. In Tshr*^hyt^* mutants, immunoblot analyses of TSHR in SN revealed the presence of a ∼60kDa species whose expression was consistent between non-circlers and circlers (Fig 9A, 9B). The 60 kDa species differs from the predicted size of its larger holoreceptor and could represent cleavage-related product [39]. In contrast, GPR37 expression in the SN revealed a 35% decrease in circling mice in comparison to non-circlers (Fig 9A, C). A recent study revealed that targeted *Tshr* ablation in the <u>hippocampus</u> regulates Wnt5a/β-catenin signaling and reduces neurogenetic pathways integral to learning and memory [11, 12]. GAP-43, an intrinsic determinant of synaptic growth and plasticity, neural regenerative marker, is reduced in nigral dopaminergic neurons of PD patients [40], and responsive to inflammatory mechanisms linked to repair or replacement of neurons [40–42]. Our analysis found a nearly three-fold increase in GAP43 in SN of circlers when compared to non-circlers (9A,D), which may reflect a compensatory response to DAN deficit or injury. However, the finding that neuronal GAP43 can be positively impacted physical activity [43], and that dopaminergic neurogenesis in the SNpc of weaver mutants is enhanced by a BDNF analog [44, 45] suggests that GAP43 alteration in Tshr^hyt^ mutants may also point to the complexities of hyperkinetic activity of circling behavior.

**Fig 9.**
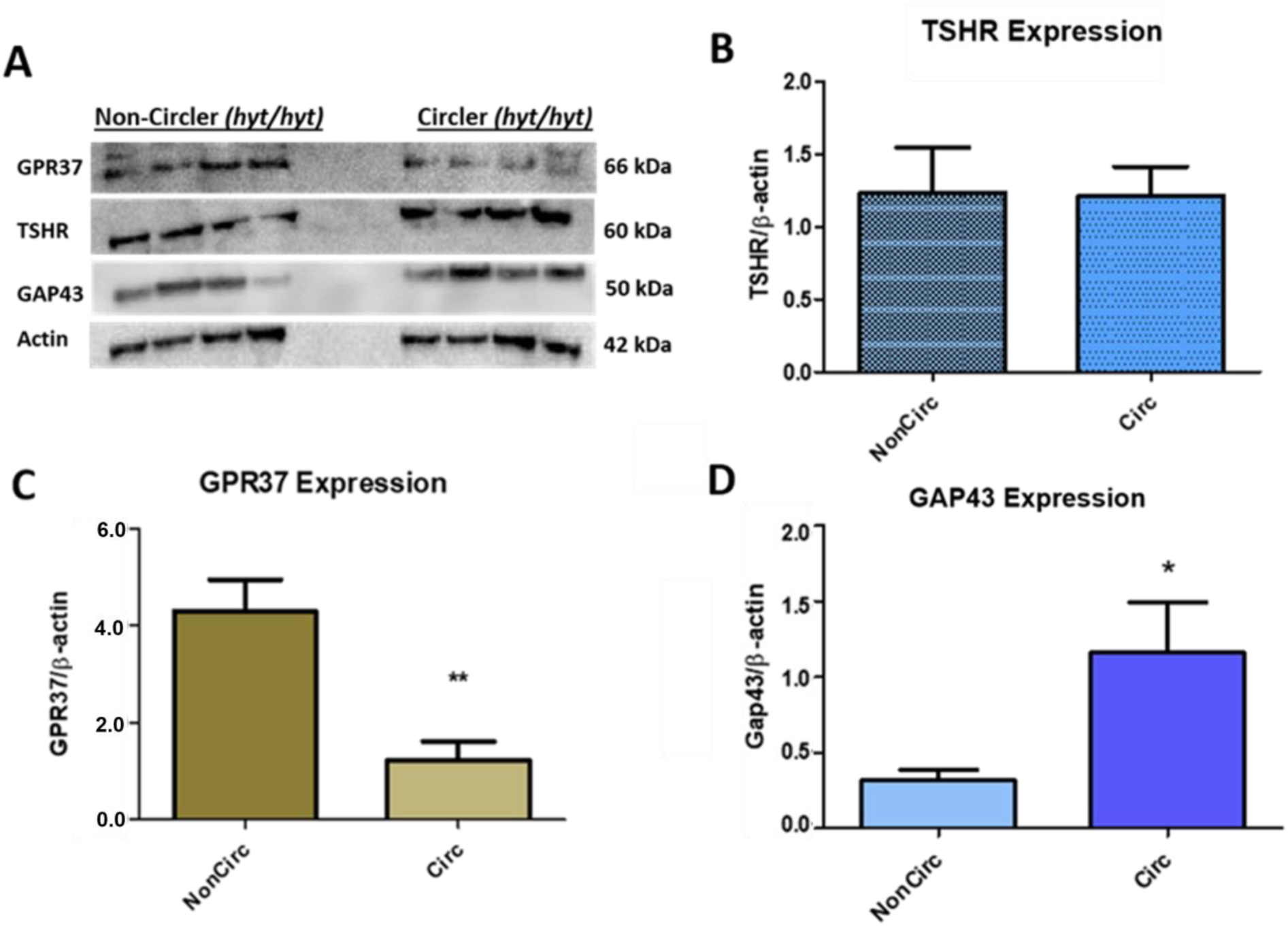
Class A GPCRs and GAP43 expression in SN tissues of non-circling and curling mutants. Representative immunoblots (A) and quantification of TSHR, GPR37, and GAP43 expression in SN/VTA tissues of non-circlers and circlers homozygous Tshr*^hyt^* mutants (C-D; n=4-5/group); p values were calculated using the student’s t test. *p < 0.05, **p < 0.01.

TSHR is expressed in spiny projection neurons, microglia, and peripheral T cells, and purportedly mediates interactions among neurons, endothelial cells, and microglia [46, 47] and the fact that the Tshr*^hyt^* (Pro556Leu) mutation undermines ligand–receptor signaling [3, 48], we examined whether astroglial markers differed in the SN between non-circling and circling mutants. Expression analyses of SN in circling mice relative to non-circling Tshr*^hyt^* revealed distinct alterations in astrocytic and microglial markers: GFAP decreased by approximately 45 %, whereas IBA1 expression increased by 35 % (Fig 10). Because both homozygous groups exhibit severe hypothyroidism, these findings suggest that the reduction in TH+ DANs may be associated with abnormal astroglial activation and neuroinflammatory signaling within the SN. Elucidating the molecular factors underlying these differences warrants further investigation.

**Fig 10.**
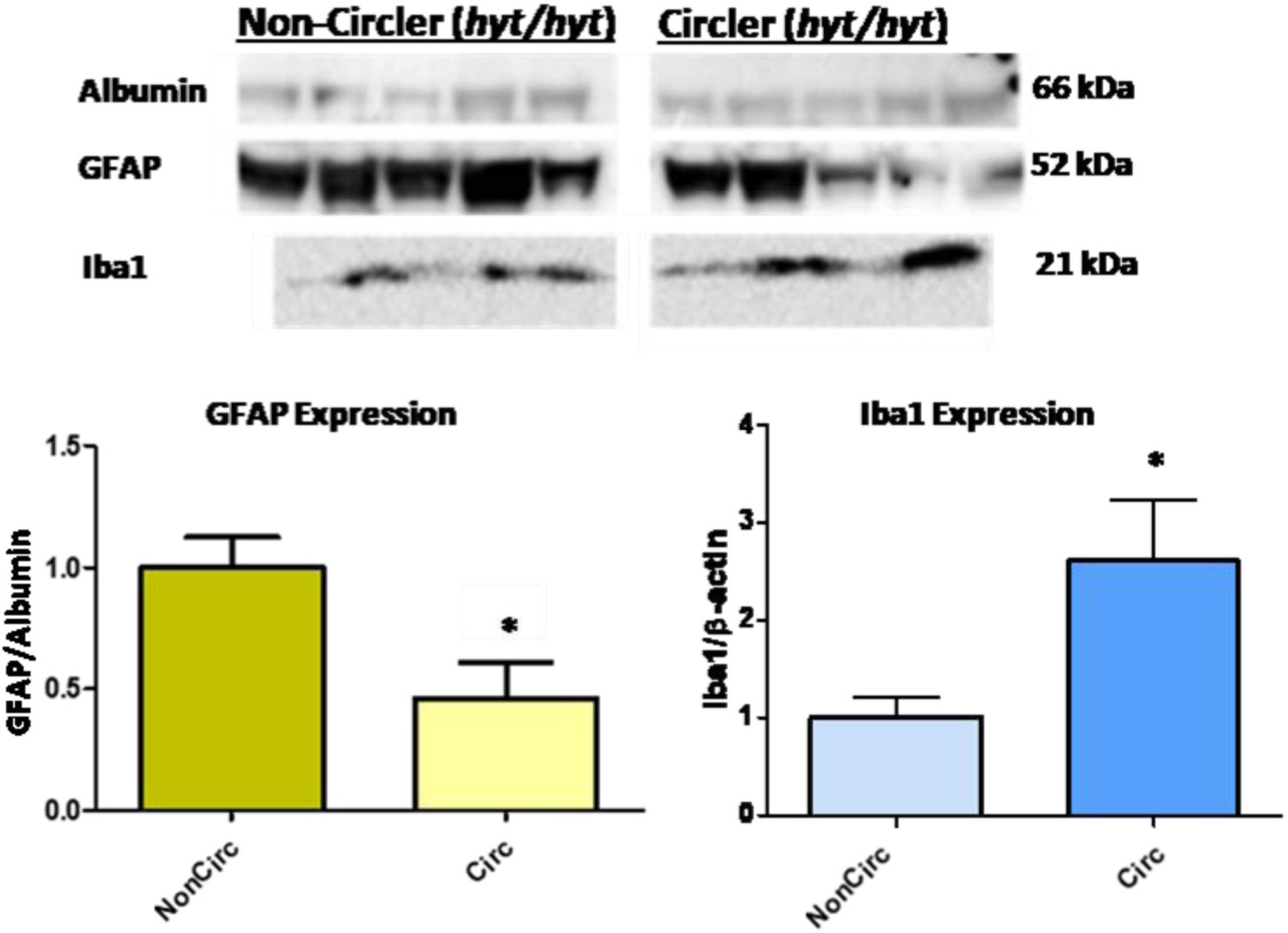
Expression of neuroinflammatory markers in Tshr*^hyt^* mutants. Representative immunoblots (A) and quantification of GFAP and IBA1 in SN tissues of homozygous non-circling and circling mutants (n=4-5/group). Data represent means ± SEM. Statistical significance was determined using the student’s t test; *p< 0.05, albumin and β-actin served as normalizers.

Endogenous forms of tau and alpha-synuclein play important physiological roles in regulating dopaminergic neuron development, microtubule stability, and dopamine synthesis [49–53]. Recent findings reveal that tau haploinsufficiency leads to selective loss of VTA DANs in the early postnatal stages of midbrain neurodevelopment [54]. Hence, evaluating potential differences in endogenous tau and synuclein expression provides clues to underlying TH and DAN deficits in SN of circling Tshr*^hyt^* mutants. An examination of tau expression in SN of Tshr*^hyt^* homozygotes revealed oligomeric immunoreactive tau species (ranging from 55-85 kDa) that were increased in circling mice (Fig 11A, B). We observed a notable decrease in a smaller, 20 kDa anti-tau species that was identified in both groups of mice that was less prominent in circling mice (Fig 11A,C). The presence and detrimental effects of abnormal cytoplasmic, aberrant forms of α-syn accumulation in neurons and glia contribute to synucleinopathies related to PD [55, 56]. *In vivo* and *in vitro* studies show that overexpression of alpha-synuclein inhibits TH expression and activity, DA synthesis, and injury to DANs [57–60]. Quantitative analysis revealed a ∼3-fold elevation in α-synuclein expression in circling mice compared with non-circler controls, consistent with the visualized increase in exclusively monomeric form (Fig 11A,D). The w*eaver* PD mouse shows increased levels of phosphorylated α-synuclein (Ser129) in the midbrain, striatum, and cortex, consonant to dopaminergic degeneration [61]. While these researchers did not analyze synuclein levels in the SN of the *weaver* mutant. These reports are insightful for future investigation to determine if Tshr*^hyt^* circlers possess differences in endogenous, non-phosphorylated and phosphorylated synuclein and tau.

**Fig 11.**
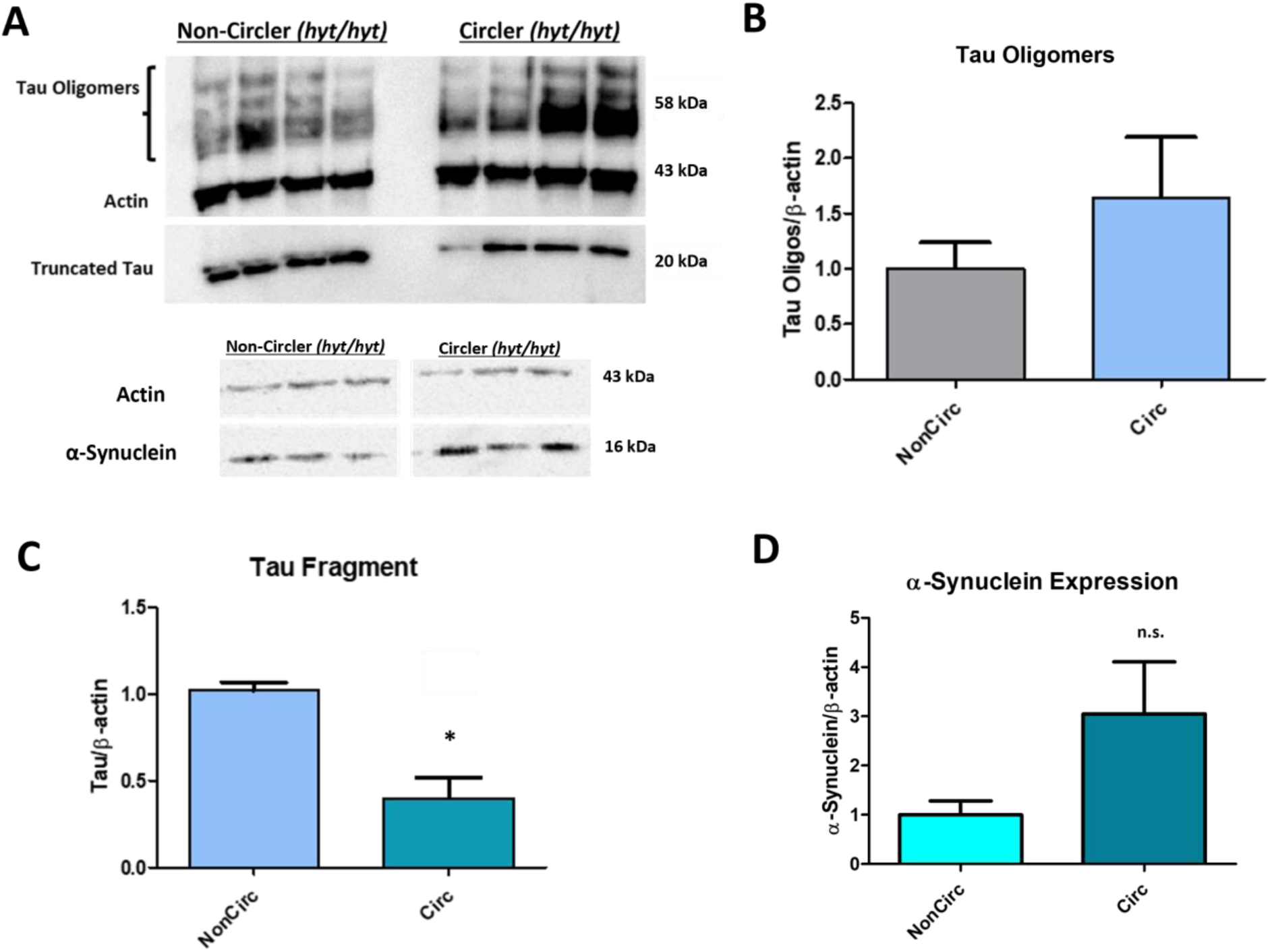
Tau and α-synuclein expression in Tshr*^hyt^* mutants. Representative immunoblots (A) and quantification of immunoreactive Tau species (B,C) and alpha-synuclein profiles in SN of non-circling and circling homozygous Tshr*^hyt^* mutants (n=4-5/group). Though not significant, there was ∼3-fold elevation in α-synuclein expression in circling mice (3.05 ± 1.06) compared with non-circler controls (1.00 ± 0.28). Data represent means ± SEM. P values were calculated using the student’s t test; p < 0.05, n.s., non-significant.

Differential expression of neuroprotective GPR37 coupled with altered neuroinflammatory markers within SN of circling mutants and are not merely a function of systemic thyroid deficiency. Rather, they raise intriguing questions about extrathyroidal influences on DA regulation and neuronal-glial homeostasis. Researchers have identified novel roles for the peripheral dopaminergic system in adipose tissue, where functional DAR mediate prolactin secretion, and regulate adipokine/cytokine release, and bioactive DA [62]. Studies in Tshr*^hyt^* homozygotes demonstrate an integral role of TSHR in adipose tissue lipolysis that is undermined by the *hyt* mutation [48]. Thus, the exploring how neuro-adipose connections that promote cytokine production [63], neuro-immune interaction and brain glucose regulation [64] and may impact DA homeostasis in peripheral tissues of Tshr^wild^ and Tshr*^hyt^* mutants is a subject of future investigation.

## Discussion

### Genetic transmission of the Tshr*^hyt^* circling trait

The present study reports genetic transmission of sporadic circling behavior in Tshr*^hyt^* mutant mice to better understand the relationship between circling behavior and DAN deficiency in the SN brain regions. The application of sib-pair modeling methods in Tshr*^hyt^* breeding strategies is a powerful tool to study inheritance patterns of spontaneous circlers behavior and DA TH neuron deficits, as it requires no prior knowledge about the mode of inheritance, penetrance or disease allele frequency. Strategic breeding and pedigree analysis within four and five generations of independent Tshr*^hyt^* Families revealed evidence of autosomal recessive transmission of the spontaneous circling behavior in homozygous (*hyt/hyt)* mutants. Evidence of P1 mating between homozygous non-circlers and homozygous circlers illustrates the wide spectrum of both genetic variability and penetrance complexity. Table 2 summarizes correlation of predicted genotypes related to the anticipated phenotypes where the degree of penetrance is derived from the inheritance of circling behavior, which is unlikely to be exclusive to the *hyt* allele and strict Mendelian transmission of circling trait. Indeed, pedigree analysis reveals unpredictable circling phenotype, suggesting an independent hierarchical locus for the circling trait and direction (*C>c_1_>c_2_*).

Circling trait segregated in a manner that is most consistent with autosomal recessive inheritance involving multiple mutant alleles (*C>c_1_>c_2_*) at a single locus. Within pedigrees, affected individuals predominantly appeared in later generations, while founders and earlier generations were uniformly phenotypically normal. This pattern excludes autosomal or X-linked dominant inheritance, as well as mitochondrial transmission, and instead indicates that both parents of affected individuals must be phenotypically normal carriers. Taken together, the inheritance of the circling trait demonstrates several key features. First, the circlers trait shows complete penetrance for the homozygous recessive genotypes for counterclockwise and clockwise direction (*c₁c₁,* and *c₂c₂,* respectively), as no individuals inferred to be homozygous normal or heterozygous display circling phenotype. Second, the phenotypes show no sex bias, confirming that the underlying locus is autosomal. Third, the coexistence of two recessive direction-specific alleles explains why some sibships contain only counterclockwise circlers, others only clockwise circlers, and others both. Pedigrees revealed that clockwise parents could produce counterclockwise offspring. One inference is that circling direction is unstable or governed by multiple loci, an interpretation that conflates phenotypic expression with genotype. Recognition of *incomplete penetrance* and variable expressivity is therefore essential for correct genotype assignment and resolves the apparent paradox without proposing additional genetic complexity.

Circling behavior occurred predominantly in homozygous (*Tshr^hyt/hyt^*; n = 74) mice, with only a few heterozygous (*Tshr^+/hyt^*; n = 2) and no wild-type (*Tshr^+/+^*; n = 0) individuals, indicating that both circling and dopaminergic neuron (DAN) vulnerability are associated with dose-dependent hypothyroidism. The finding that few heterozygous mice (HW2, HW4, Pedigree 4) initiated spontaneous, bi-directional circlers illustrates the complexity of multifactorial (epigenetic, environmental, social) influences the circling trait. Determining if heterozygous mice experience loss of DANs is a subject of future investigation. Whether DAN deficits arise independently from hypothyroidism or are secondary to circling remains unclear. Nevertheless, *Tshr^hyt^* mutants provide a valuable model for elucidating the biological and physiological basis of dopamine regulation and for examining how epistatic mechanisms shape genotype-phenotype relationships in nigrostriatal development and function. Incomplete penetrance within the Tshr*^hyt^*-associated circling model likely reflects variable threshold activation of motor circuits rather than genotypic inconsistency. Animals homozygous recessive at a single locus (*c₁c₁ / C₂C₂* or *C₁C₁ / c₂c₂*) may fail to exhibit directional circling when compensatory pathways or dopaminergic tone mitigate underlying asymmetry. In contrast, compound homozygotes (*c₁c₁ / c₂c₂*) show epistatic suppression, in which concurrent recessivity at both loci abolishes directional bias—producing a non-circling phenotype through loss of coordinated lateralization rather than stochastic penetrance failure. This distinction underscores that penetrance variability arises from physiological modulation of circuit output, whereas epistasis reflects genetic interference between loci converging on shared motor substrates.

Few animal models for neurodegeneration serve to comprehensively address the neuronal cell loss in the nigrostriatal pathway and age-related neurodegenerative disease progression, however, there are carefully thought-out attempts to acquire and develop models that can provide genetic and environmental components to be analyzed for those who exhibit motor abnormalities. Given the many primary and secondary abnormalities associated with the congenital hypothyroidism of the Tshr*^hyt^* strain assert that the cause of circling in these mice is exclusively by DA dysregulation. Circling or rotational behavior are indicative of vestibular and basal ganglia disorders in genetic animal models for cognitive and neuropathological features [65, 66], and caution must be exercised to avoid unjustified assignment of rotational or movement abnormalities strictly to dopaminergic deficiency. Nigrostriatial imbalance and rotational movement is observed in the chakragati mouse is a principal component of the basal ganglia [67]. Koshikawa [68] hypothesized that such behavior is produced by asymmetric circularity within the nucleus accumbens from which neuronal projections originate through the A9 cell area to the striatum. Despite its locomotor hyperactivity and lack of significant dopaminergic cell loss in the substantia nigra, there is diminished enthusiasm that the circling *ci2* rat is a suitable PD model [24, 25], however the alterations in nigrostratial dopamine suggests a link between dopamine regulation and vestibular compensation [69, 70]. Importantly, while **v**estibular disorders can be associated with altered dopamine neurotransmission, possibly affecting vestibular compensation and related symptoms, there is no evidence that vestibular disorders directly cause DAN loss. Thus, TH expression deficits and DAN deficiency in SN and VTA regions of Tshr*^hyt^* mutants is likely a feature neurodegenerative disease, and not vestibular pathology.

The *weaver* mouse movement abnormalities of ataxia, curled posture, gait instability, hypertonia, and tremor [71] are linked to combined death of both the cerebellar granular neurons and midbrain dopaminergic cells that is coupled to neuroinflammatory mechanisms [72]. Given the shared phenotypes of *weaver* and Tshr*^hyt^* phenotypes hypothyroidism and DAN deficits of the SN, and somatic abnormalities of cerebellar abnormalities, dwarfism, and reduced fertility [4, 5, 20, 71, 73–76], the parallel features of both strains allow for future studies to delineate the molecular and cellular mechanisms that related to DAN development and function in the SN and VTA. Additionally, evaluating the effects of hypothyroidism and TSH-TSHR signaling, on prenatal and postnatal basal neuroganglia in Tshr*^hyt^* is warranted. Interestingly, in *weaver* mutants T4 replacement does not rescue, but accelerates DAN degeneration [77]. It is unknown what effect T4 supplementation has on DAN populations in the Tshr*^hyt^* mouse; in our study, T4 supplementation to enhance fertility for breeding of male and female homozygous (*hyt/hyt*) circlers [78], did not interrupt or alter circling behavior. Finally, the absence rotational and behavioral abnormalities in rodents treated with antithyroid agents, or in animal model that harbor knockout, silencing, or targeted mutagenesis of *Tshr* [79–81], emphasizes that thyroxine deficiency alone does not impact circling in Tshr*^hyt^* mice.

### Behavior

Studies in mice with severe dopamine loss (Parkinson’s models) show that L-DOPA stimulates both normal and dyskinetic movements via D1 receptor activation [82]. When activated by stimulants or dopamine agonists, rats and mice exhibit vigorous rotational movement for the duration of drug activity. Unilateral lesions typically produce neglect of the contralateral side and a tendency to initiate voluntary responses toward the ipsilateral side [83]. Acute administration of L-DOPA markedly attenuated spontaneous circling behavior in homozygous Tshr*^hyt^* mice, which supports the hypothesis that dopamine regulation may be a central, but not exclusive driver of circling phenotype. The finding that L-DOPA reduced circling in Tshr*^hyt^* mutants differs significantly from the response of other rodent circling mutants, where L-DOPA treatment often increases locomotor behavior under DAN ablation. Specific, targeted nigrostriatal lesion paradigms demonstrate ipsilateral rotational movement that is initiated by single 6-OHDA lesion that is often controverted by subsequent administration of L-DOPA or amphetamine [84, 85]. Unlike unilateral 6-OHDA ablation of DANs, Tshr*^hyt^* circlers possess bilateral deficits of DANs within SN and VTA regions [5], which may account for its unique response to L-DOPA treatment. The notable difference in the L-DOPA response in circling Tshr*^hyt^* underscores the need to assess dopaminergic tone, dopamine receptor content, and biochemical makeup of SN, VTA, and stratal hemispheric regions that are ipsilateral and contralateral to the circling direction. Tshr*^hyt^* mutants should be included in the arsenal of reliable rotational models to screen potential anti-parkinsonian drug interaction with dopamine receptors, and novel therapeutics where dopamine dysregulation syndrome parallels many behavioral features of psychostimulant addiction [86–89] is also noted.

### Nigrostriatal gene expression

While TSHR expression within the SN region did not differ between non-circling and circling homozygous mutants, reduced expression of GPR37 in SN of circling mice suggests that its neuroprotective function is compromised. Reduction of the neuroprotective receptor GPR37 in the substantia nigra SN of hyperkinetic Tshr*^hyt^* circling mutants suggests that neuroinflammatory mechanisms may compromise dopaminergic neuron (DAN) stability. Exogenous expression of Pael-R (GPR37) in the substantia nigra *pars compacta* induces endoplasmic reticulum (ER) stress and leads to dopaminergic cell death [34]. Similarly, TSHR mutations leading to receptor dysfunction cause intracellular entrapment and protein misfolding, resulting in proteostasis imbalance and ER stress [90], processes that contribute to the inflammatory pathogenesis of neurodegeneration [91–94]. Under neuropathological conditions, microglia are rapidly activated in response to neuronal damage. Circling Tshr*^hyt^* homozygotes possess altered profiles of astroglial markers (GFAP, IBA1), suggesting that inflammation initiates or facilitates phenotypic transformation of astroglial and microglial cells in the SN of circling Tshr*^hyt^* mice. IBA1, a signature of activated microglia, are considered primary participants in neuroinflammatory mechanisms that promote dopaminergic neurodegeneration in PD [95]. The inverse expression profiles exhibited by astroglial markers in circling mice SN tissue (GFAP decrease; IBA1 increase) may reflect compound effects of hypothyroidism and DAN degeneration. Recent findings by Kim and coworkers [96] reveal a reciprocal link between microglia and AD pathogenesis, and that localized brain hypothyroidism results in reduced microglial immune response and increased AD pathogenesis. Understanding how thyroid supplementation in Tshr*^hyt^* homozygous circling and non-circling mutants will better elucidate distinctions between the thyroidal and non-thyroidal contribution to DAN vulnerabilities within the SN regions.

Our results show changes in tau and a-syn expression in SN between non-circlers and circling Tshr*^hyt^* mutants. Alongside decreased tyrosine hydroxylase (TH) expression, circling mice possess elevated endogenous oligomeric tau species and a-synuclein. Within dopaminergic systems, α-synuclein acts as a negative regulator of dopamine synthesis by modulating TH expression and activity [49, 97], and native mouse alpha-synuclein acts within critical windows for development of SN dopaminergic neurons that shape extensive axonal growth and branching toward striatal targets [50]. Concurrently, microtubule stability—tightly regulated by tau— remains essential for structural integrity, axonal guidance, and cellular stress resistance in neurons [98]. The accumulation of tau (neurofibrillary tangles) and α-syn (Lewy body) are associated with deterioration of motor and cognitive functions in rodent models of PD [99–101]. Neurotoxicity results from protofibrils that disrupt normal cell function, leading to harmful effects on nearby cells. Imbalances of tau-α-synuclein [102] are suspected to contribute to cognitive impairment or gait disturbances ^103^. Expression of wild-type, human α-synuclein in transgenic mice can drive dopamine neurodegeneration in the absence of the disease-causing mutations [55, 104, 105], and ageing-related tau astrogliopathy severely affects the substantia nigra [106]. Tshr*^hyt^* mutants present new opportunities to further delineate relationships between endogenous tau co-pathology disease progression in synucleinopathies resulting from changes in endogenous forms of tau and α-synuclein.

The findings in this study do not reveal the timing, or mechanism(s) basis of dopaminergic neuronal deficits in the Tshr*^hyt^* circling mutants. While adult neurogenesis in the substantia nigra is limited under normal conditions, it can be enhanced by injury, neuroinflammatory, or environmental cues, suggesting a potential endogenous repair mechanism for dopaminergic neuronal loss in Parkinson’s disease and related disorders [107, 108]. The *weaver* mutant displays nigral degeneration of SNpc neurons largely by PN30 [109] that is associated with increased activation of astrocytes and limited activation of microglia [110]. The recent generation of a heat shock protein family A member 9 (HSPA9) haploinsufficient mouse that displays TH+ neuronal deficits in the SN, increased apoptosis and PD-like motor deficits [111]. GAP-43 expression was also elevated in the SN of circling mice, suggesting the possibility of compensatory neurogenetic mechanisms in response to DAN deficits. Interestingly, *weaver* mutants demonstrate neurogenetic capacity in the SNpc when treated with BNN-20 a synthetic analog that mimics the neurotrophic effects of BDNF analog ^45^. Intriguing questions about how circling or rotational behavior may mimic the well-documented positive biochemical and physiologic effects of exercise on BDNF expression, neurogenesis, and cognitive function across nigrostriatal pathways [112]. In this vein, examining the brains of rodents that undergo repetitive circling/rotational movement within and “exercise/neurotrophic” framework may reveal novel biochemical, physiologic and therapeutic insights (i.e., age, sex, degree or intensity of movement activity) related to neural plasticity, DAN homeostasis, DA regulation [25, 113–116]. This concept is supported by recent evidence of neuroplasticity and neurogenetic capacity within the adult SN [107, 117, 118].

Following this, a critical question is whether dopaminergic neuron (DAN) deficits in Tshr*^hyt^* mice are established prenatally or postnatally, and the extent that hypothyroidism (or elevated TSH) governs dopaminergic neurodevelopment and homeostasis. PD neurodegeneration begins years to decades before the onset of motor symptoms [119, 120]. Maternal–fetal interactions and fetal positioning can modulate intrauterine hormone exposure, thereby shaping both neuronal architecture and postnatal behavioral outcomes [121]. Congenital hypothyroidism, together with postnatal environmental factors or social cues, may converge to facilitate events leading to DAN vulnerability and circling behavior [122]. Though limited in their sensitivity to detect early-stage PD, conventional clinical diagnostics based on movement assessments and neuroimaging constitute the arsenal of non-invasive and reliable biomarkers for early detection and disease monitoring of dopaminergic dysregulation [123, 124]. The majority (∼76%) of spontaneous circling in Tshr*^hyt^* mutants was initiated between postnatal days 30-90, and may suggest a human cohort equivalent of 13-23 years [125], and may have some relevance to non-genetic forms of young PD. Identification of prodromal features in Tshr*^hyt^* homozygotes—prior to initial circling behavior, may provide a valuable approach for recognizing early dopaminergic dysfunction that are predisposed to circling and DAN deficits.

### Significance of TSHR

More than 264 different TSHR mutations have been described in the TSHR gene in the Human Gene Mutation Database (HGMD) as of November 2024 (http://www.hgmd.org). Monoallelic and biallelic forms of TSHR loss-of-function (LOF) mutations alter amino acid sequences or key residues of TSHR to activate or impair receptor expression, post-translational processing, or signaling through partial or complete TSH resistance [90, 126–128]. Many nonautoimmune LOF alterations of TSHR signaling can lead to systemic or localized hypothyroidism. TSHR activation is mediated through biphasic regulation of cAMP production by low and high TSH levels, respectively [129, 130]. Further explication of the Tshr*^hyt^* recessive (P556L, IV TMD) mutation [131]. *In vivo* and *in vitro* studies reveal that the highly conserved Pro556 is essential for TSH binding with extracellular and transmembrane domains of the TSHR [132]. Importantly, anecdotal evidence indicates the dominant negative nature of *hyt* P556L is implicated to undermine TSHR oligomeric signaling and promote endoplasmic reticulum stress in thyrocytes and extrathyroidal tissues in Tshr*^+/hyt^* heterozygotes [3, 90, 133]. An interesting parallel to Tshr*^hyt^* is the identification of a (missense) consanguineous Pro556Arg TSHR mutation (Arg) in a Turkish family that associates with severe mental retardation [134]; the extent to which mental abnormalities are attributed to systemic thyroid hormone deficiency in this population is unknown. Findings in the Tshr*^hyt^* mutants indicate that alteration of key residues of specific transmembrane domains of TSHR [135] may undermine dopaminergic neurodevelopment and homeostasis. Findings in the Tshr*^hyt^* mutants indicate that alteration of key residues of specific transmembrane domains of TSHR may exert significant extrathyroidal impacts [135], including areas of the brain where it may interact with other neurotransmitter systems. The Tshr*^hyt^* mutation induces *in vivo* lipolysis in adipose tissues [3], which are abundant in dopamine and dopamine receptors [136]. In this vein, the widespread localization of TSHR in the CNS, and strong evidence that TSH/IGF1 receptor crosstalk regulates signaling in many extrathryoidal tissues [129, 138, 139], argue that inclusion of Tshr*^hyt^* mutants in such investigations may better elucidate how non-autoimmune *TSHR* mutations [7, 135] facilitate pathogenesis of monoaminergic signaling [140–143], neuro-glial homeostasis, and cognition. Characterization of Tshr*^hyt^* mutants highlights the importance of further research into the etiology of PD. Understanding these processes could lead to more effective diagnostic approaches and treatments to slow or prevent disease progression.

### Limitations of the study and future outlook

Although mice of a single inbred strain are generally considered isogenic, subtle genomic variations may persist [144]. Existing animal models of neurodegeneration rarely recapitulate the full extent of neuronal loss within the nigrostriatal pathway or the progressive nature of age-related disease, and only a few rodent models of PD develop DA neurodegeneration [145]. Despite breeding many Tshr*^hyt^* homozygous mutants, the incomplete penetrance of the unpredictable circling phenotype made for the limited production of circling mice, resulting in budgetary constraints and impracticalities. The effects of hypothyroidism in homozygous mutants rendered some (non-circling and circling) mice unsuitable for breeding and limited our ability to appropriately age-match non-circling and circling groups to achieve sample sizes for statistically valid analysis between groups, especially as the mice grew older. These challenges limited the extent of additional immunoblot analysis of multiple factors in SN tissues; the findings in this report serve as a first stage analysis that will shape future experimentation of tissue-specific profiles of gene expression in the homozygous Tshr*^hyt^* circlers. Going forward, it is necessary to perform extensive anatomical, immunohistological and biochemical analyses of neuroinflammatory, neurogenetic, potential apoptotic, and catecholaminergic densities of DA, DA receptors within the SN and VTA regions throughout the nigrostriatal architecture in circling and non-circling mutants, alongside their wild type cohorts. Our findings herein sought to evaluate genetic transmission of circling trait behavior and biochemical markers associated with DAN differences in SN tissue of non-circling and circling homozygotes. Extensive quantitative measures of gait, hindlimb clasping, postural sway, and kyphosis [146] in Tshr*^hyt^* mutants should be conducted to determine if DAN loss and DA regulation align with other movement disorders. Finally, the distinctive characteristics of the Tshr*^hyt^* mutant support its inclusion among established animal models of Parkinson’s disease, providing a valuable framework for advancing neurodegenerative research.

## Supporting information

Supplemental File Video Female Circ

Supplemental File Video Male Circ

## Acknowledgments

Generous thanks and support from WFT, the Department of Biochemistry and Molecular Biology, and the Howard University College of Medicine in the preparation of this work.

## Supporting information

### Supplemental S1 Figures

**Pedigree profiles, recessive inheritance of circling trait**

**Recessiveness of circling trait.**

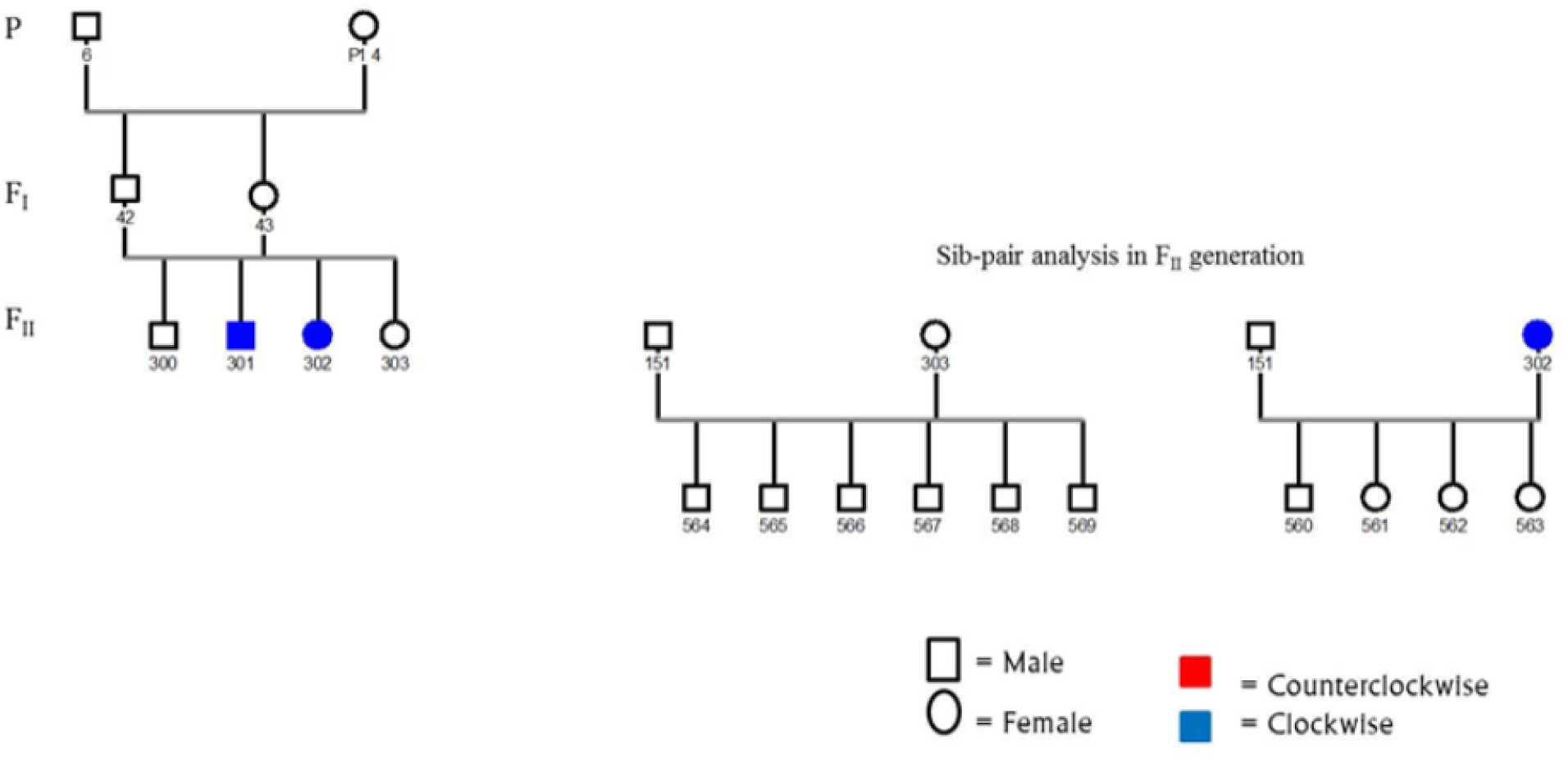

1. **Unaffected parents producing affected offspring.** In each pedigree, the P or F₁ generation shows phenotypically normal individuals who later produce circling progeny (either clockwise or counterclockwise). This indicates that both parents are **carriers** of recessive alleles— heterozygous at one or both loci—yet do not express the trait themselves.
2. **Direction**-**specific segregation among siblings.** The appearance of both clockwise (red) and counterclockwise (blue) circlers within the same sibship demonstrates that recessive alleles at **two independent loci** can segregate separately, producing distinct phenotypes only when homozygous.
3. **Loss of phenotype in subsequent generations.** Later generations (FIV and beyond) revert to non-circling phenotypes, confirming that transmission of at least one dominant allele (*C*) at either locus restores normal behavior—another hallmark of recessive inheritance.

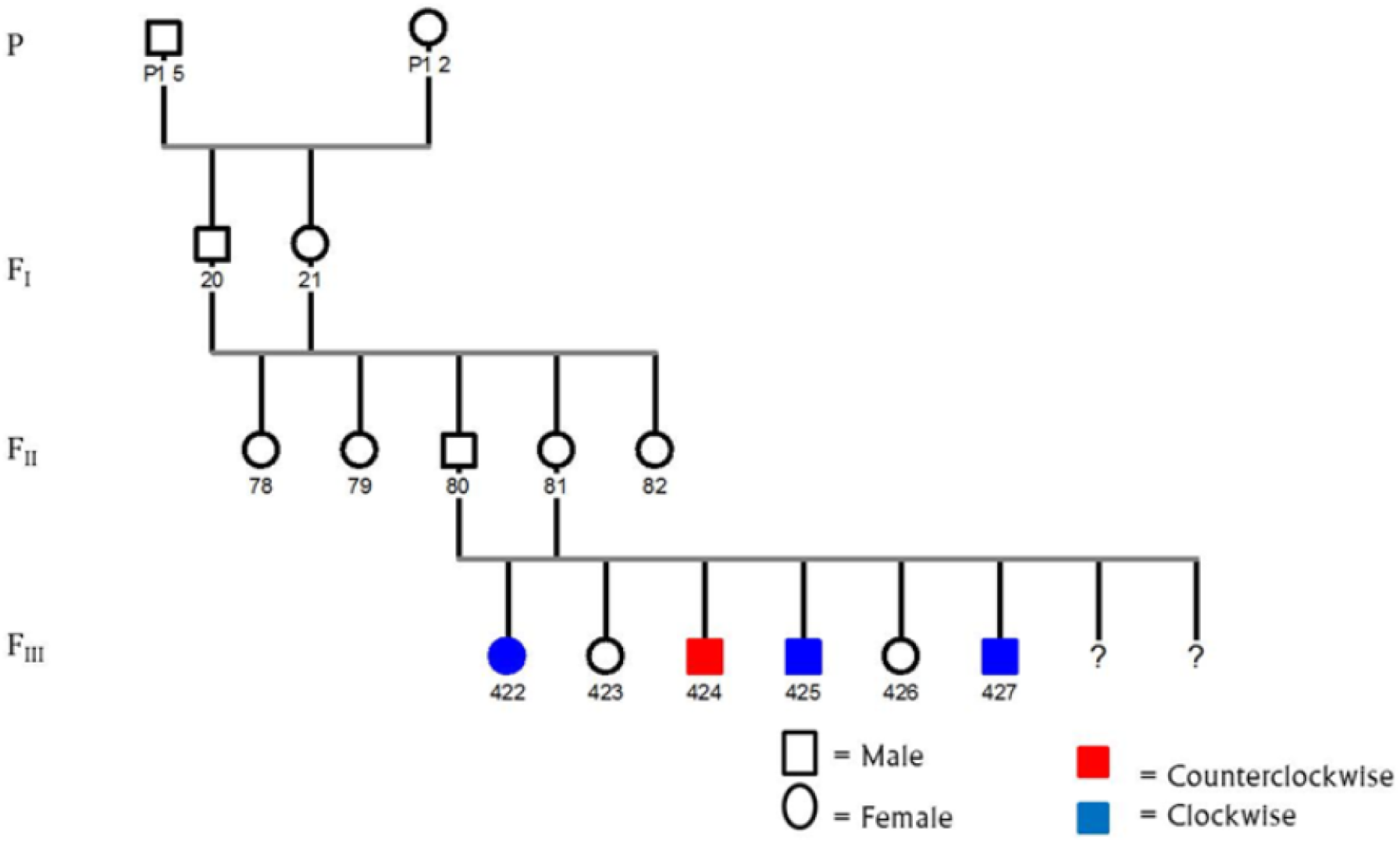

Together, these pedigrees show that the circling trait is **recessive and direction**-**specific**, expressed only in homozygous individuals (*c₁c₁* or *c₂c₂*) and suppressed when dominant alleles are present. This pattern supports the **two**-**locus epistatic model**, where recessivity at either locus yields circling, and combined heterozygosity masks the phenotype entirely.

**(Family V)** Counterclockwise and clockwise hyt *circlers from non*-*circling parents illustrate two*-*locus recessive inheritance of directional circling behavior.* Parents F₈₀ × F₈₁ produced both clockwise (*c₂/c₂*) and counterclockwise (*c₁/c₁*) offspring, consistent with double heterozygosity (*C₁c₁ / C₂c₂*) in phenotypically normal parents. The coexistence of both circling directions within one sibship supports independent recessive loci governing opposite motor asymmetries, while the absence of affected progeny in subsequent generations reflects transmission of dominant *C* alleles restoring normal phenotype.

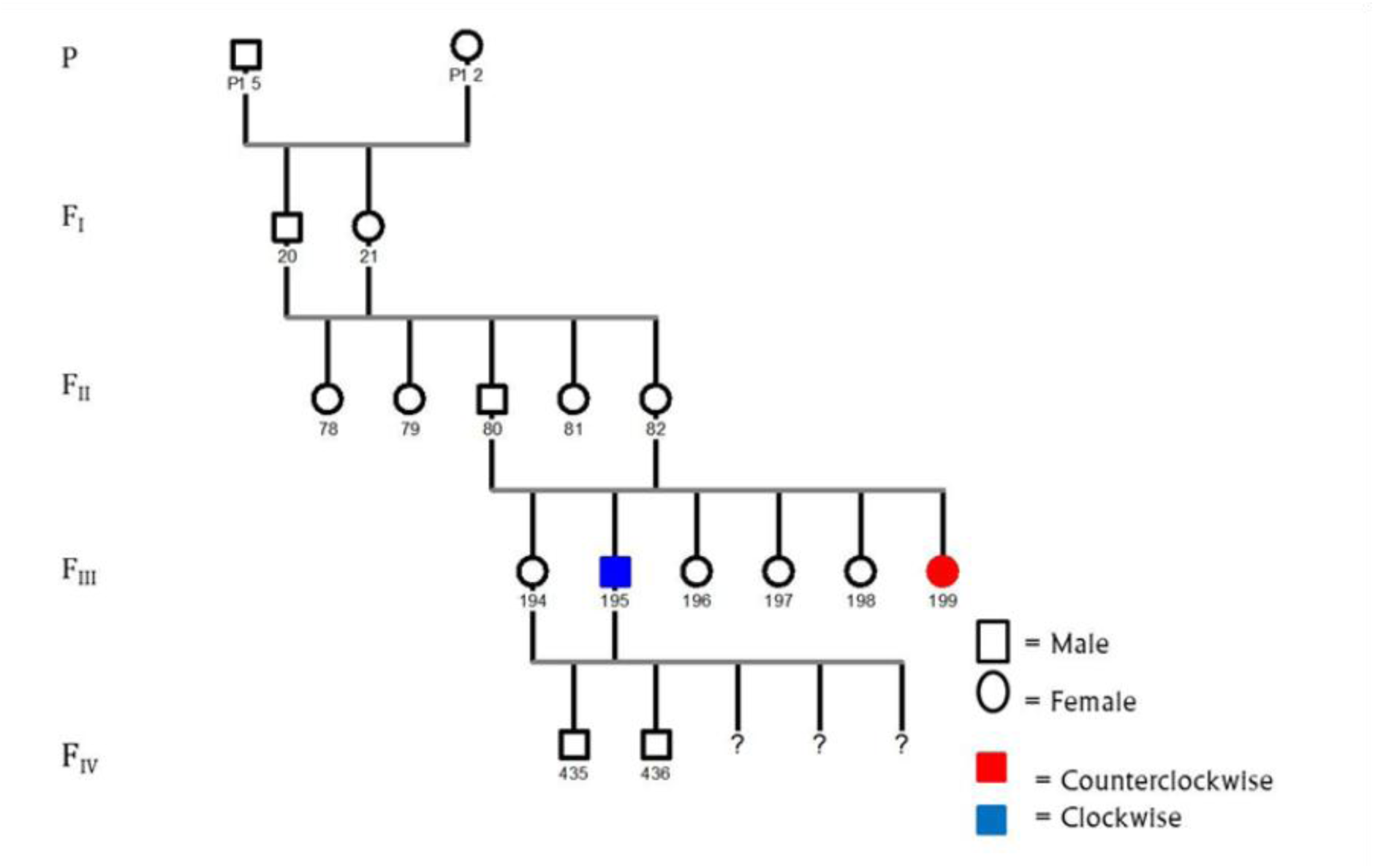

**(Family V) Generations P through F_II_** show only non-circling individuals, indicating that both recessive alleles (*c₁* and *c₂*) are carried but not homozygous in those generations.

- In **generation F_III_**, two affected full siblings appear — one **counterclockwise** (blue) and one **clockwise** (red). This dual phenotype from phenotypically normal parents is the hallmark of **double heterozygosity** (*C₁c₁ / C₂c₂*). Each parent transmits a recessive allele at a different locus, producing offspring homozygous for either *c₁* or *c₂*.
- *c₁/c₁ / C₂C₂* → counterclockwise circling. *C₁C₁ / c₂/c₂* → clockwise circling
- The absence of circlers in **generation F_IV_** confirms that subsequent matings restored at least one dominant *C* allele at each locus, eliminating homozygosity for either recessive allele.

### Summary

The pedigree demonstrates two-locus recessive inheritance of direction-specific circling behavior. Non-circling parents (double heterozygotes, *C₁c₁ / C₂c₂*) produced both clockwise (*C₁C₁ / c₂c₂*) and counterclockwise (*c₁c₁ / C₂C₂*) offspring, confirming segregation at two independent loci. The absence of affected progeny in later generations reflects restoration of dominant *C* alleles, consistent with epistatic interaction governing directional motor asymmetry.

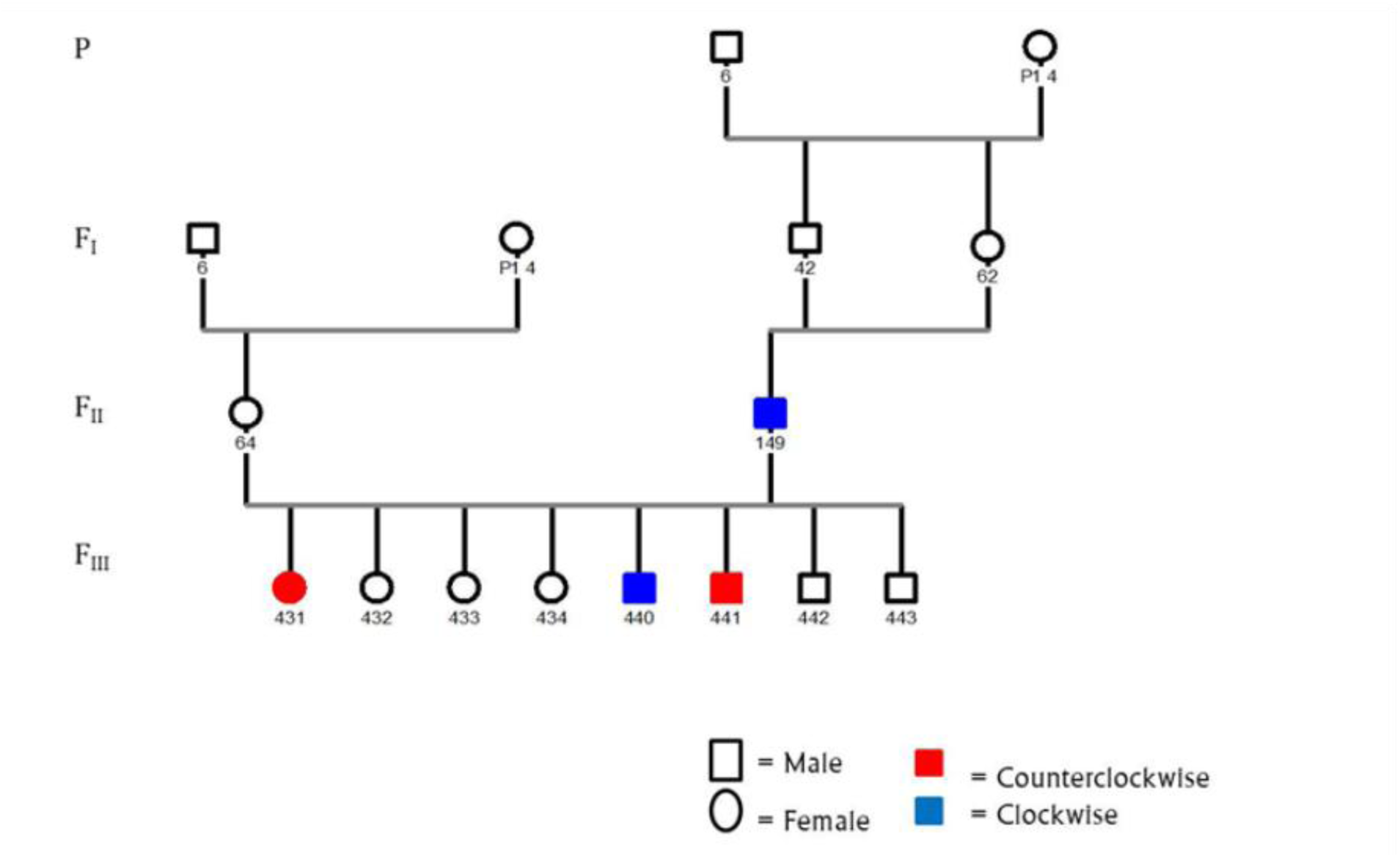

**(Family IV)** The pedigree shows non-circling parents producing both **clockwise** (red) and **counterclockwise** (blue) offspring in the same generation. This outcome cannot be explained by a single-locus recessive trait, since one locus would not yield two distinct recessive phenotypes from unaffected parents. Instead, it aligns with a **two**-**locus epistatic system** in which each locus independently governs directionality: homozygosity for *c₁* produces counterclockwise circling, while homozygosity for *c₂* produces clockwise circling. The parents are therefore **double heterozygotes** (*C₁c₁ / C₂c₂*), carrying recessive alleles at both loci but expressing a normal phenotype. Their offspring segregate into distinct circling types depending on which locus becomes homozygous recessive. The absence of circlers in later generations confirms restoration of dominant *C* alleles at one or both loci, consistent with Mendelian segregation under two independent recessive genes. In summary, the pedigree’s inheritance pattern — two opposite circling directions from non-circling parents — validates the **two**-**locus epistatic model** and rules out a single-locus explanation.

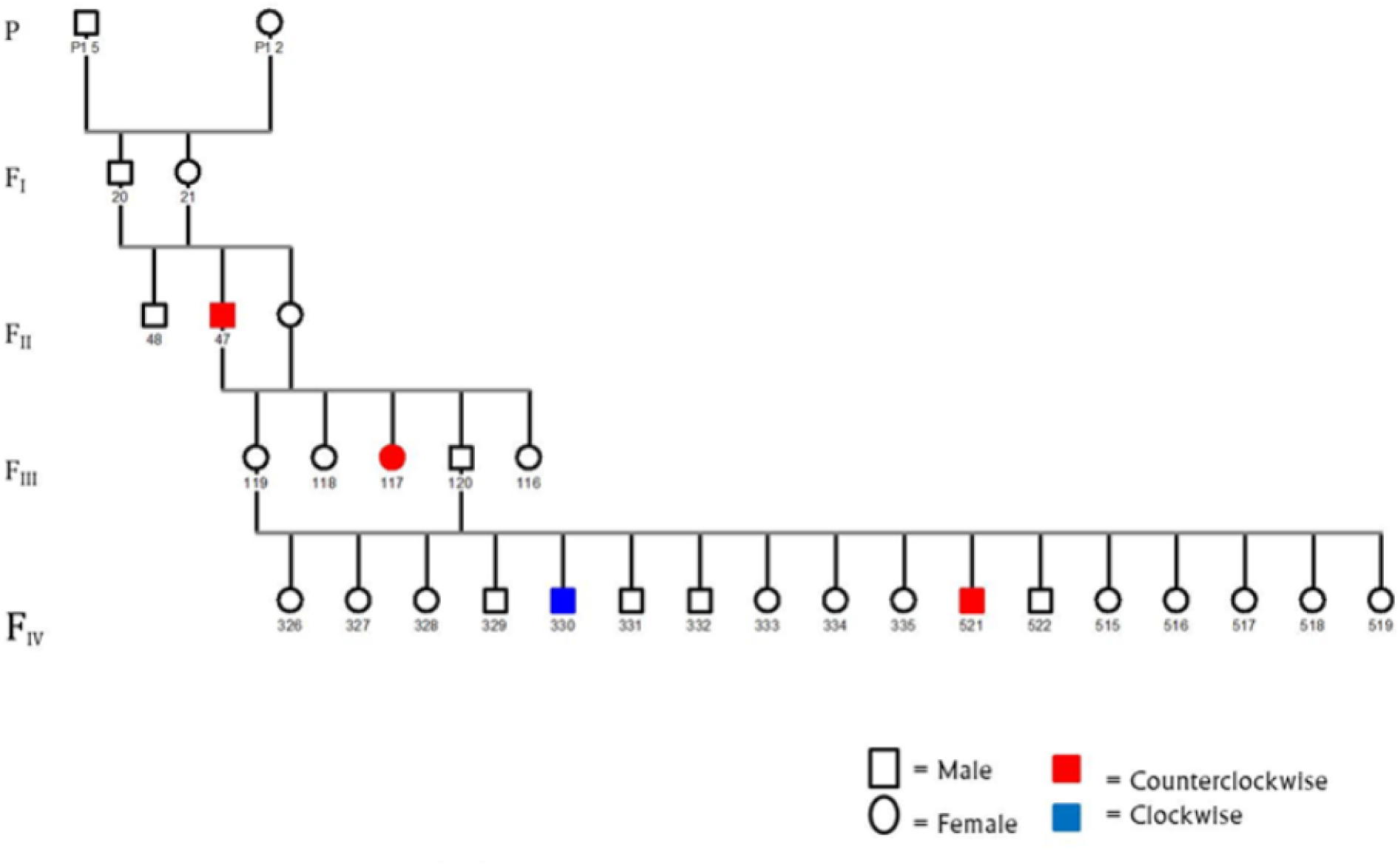

**(Family V)** The **non**-**circling parents** in generation FII produce both **clockwise (red)** and **counterclockwise (blue)** offspring in FIII. This dual phenotype from unaffected parents cannot occur under a single-locus recessive model.

- Instead, it reflects **double heterozygosity** (*C₁c₁ / C₂c₂*), where each parent carries one recessive allele at each locus. Their offspring segregate into homozygous recessive forms at either locus:

ο *c₁c₁ / C₂C₂* → counterclockwise circling
ο *C₁C₁ / c₂c₂* → clockwise circling
- The **absence of circlers in generation FIV** confirms restoration of dominant *C* alleles at one or both loci, eliminating homozygosity for either recessive allele.

In summary, the pedigree’s inheritance pattern—two opposite circling directions emerging from non-circling parents and disappearing in later generations—demonstrates **recessive segregation at two independent loci**, consistent with the **two**-**locus epistatic model**.

**S2 Video. Female #321 counter-clockwise circling behavior (sibling of 322 male circler).**

**S3 Video. Male #322 clockwise circling behavior (sibling of 321 female circler).**

## References

1. Dovonou A, Bolduc C, Soto Linan V, Gora C, Peralta Iii MR, Lévesque M. Animal models of Parkinson’s disease: bridging the gap between disease hallmarks and research questions. Transl Neurodegener. 2023 Jul 19;12(1):36. doi: 10.1186/s40035-023-00368-8. PMID: 37468944; PMCID: PMC10354932.

2. Biesiada E, Adams PM, Shanklin DR, Bloom GS, Stein SA. Biology of the congenitally hypothyroid *hyt/hyt* mouse. Adv Neuroimmunol. 1996;6(4):309–46. doi: 10.1016/s0960-5428(97)00028-9. PMID: 9183515.

3. Endo T, Kobayashi T (2012) Dominant Negative Effect of Mutated Thyroid Stimulating Hormone Receptor (P556L) Causes Hypothyroidism in C.RF-Tshr-hyt/wild Mice. PLOS ONE 7(8): e42358. 10.1371/journal.pone.0042358

4. Endo T, Kobayashi T. “Excess TSH causes abnormal skeletal development in young mice with hypothyroidism via suppressive effects on the growth plate.” American journal of physiology. Endocrinology and metabolism 305 5 (2013): E660–6.

5. Kincaid, A., Spontaneous circlers behavior and dopamine neuron loss in a genetically hypothyroid mouse. (2001) Neuroscience. 105 (4):891–8.

6. Vieira IH, Rodrigues D and Paiva I (2022) The Mysterious Universe of the TSH Receptor. Front. Endocrinol. 13:944715. doi: 10.3389/fendo.2022.944715

7. Wonerow P, Neumann S, Gudermann T, Paschke R. Thyrotropin receptor mutations as a tool to understand thyrotropin receptor action. J Mol Med (Berl). 2001 Dec;79(12):707–21. doi: 10.1007/s001090100279. Epub 2001 Sep 12. PMID: 11862314.

8. Kleinau G, Krause G. Thyrotropin and homologous glycoprotein hormone receptors: structural and functional aspects of extracellular signaling mechanisms. Endocr Rev. 2009 Apr;30(2):133–51. doi: 10.1210/er.2008-0044. Epub 2009 Jan 27. PMID: 19176466.

9. Stephenson A, Lau L, Eszlinger M, Paschke R. The Thyrotropin Receptor Mutation Database Update. Thyroid. 2020 Jun;30(6):931–935. doi: 10.1089/thy.2019.0807. Epub 2020 Apr 1. PMID: 32111150.

10. Naicker M and Naidoo S. Cellular and Molecular Distribution of Thyroid-Specific Proteins, Thyroid-Stimulating Hormone Receptor (TSH-R) and Thyroglobulin (TG) in the Central Nervous System. Neurochem Int (2022) 155:105305. doi: 10.1016/j.neuint.2022.105305

11. Luan, S., Bi, W., Shi, S., Peng, L., Li, Z., Jiang, J., Gao, L., Du, Y., Hou, X., He, Z., & Zhao, J. (2020). Thyrotropin receptor signaling deficiency impairs spatial learning and memory in mice. Journal of Endocrinology, 246(1), 41–55. 10.1530/JOE-20-0026

12. Li Y, Luan S, Ruan C, Li W, Zhang X, Ran Z, Bi W, Tong Y, Gao L, Zhao J, Li Y, He Z. TSHR signaling promotes hippocampal dependent memory formation through modulating Wnt5a/β-catenin mediated neurogenesis. Biochem Biophys Res Commun. 2024 Apr 16;704:149723. doi: 10.1016/j.bbrc.2024.149723. Epub 2024 Feb 28. PMID: 38430698.

13. Milenkovic, M., De Deken, X., Jin, L., De Felice, M., Di Lauro, R., Dumont, J., Corvilian, B., Miot, F. Duox expression and related H2O2 measurement in mouse thyroid: onset in embryonic development and regulation by TSH in adult. (2007) J of Endocrinology 192:615–626

14. Efron, B., & Tibshirani, R. J. (1994). An Introduction to the Bootstrap. Chapman & Hall/CRC. 10.1201/9780429246593 [taylorfrancis.com]

15. Wilson, E. B. (1927). Probable inference, the law of succession, and statistical inference. Journal of the American Statistical Association, 22(158), 209–212.

16. Walters E, Buchheit K, Maruniak JA. Olfactory cytochrome P-450 immunoreactivity in mice is altered by dichlobenil but preserved by metyrapone. Toxicology. 1993 Jul 28;81(2):113–22. doi: 10.1016/0300-483x(93)90003-b. PMID: 8378937.

17. Iancu, R., Mohapel, P., Brundin, P., Paul, G. Behavioral characterization of a unilateral 6-OHDA-lesion model of Parkinon’s disease in mice. (2005) Behavioral Brain research 162:1–10.

18. Bradford MM, A rapid and sensitive method for the quantitation of microgram quantities of protein utilizing the principle of protein-dye binding, Anal Biochem, 72, 248–254 (1976).

19. Flanders WD, Khoury MJ. Extensions to methods of sib-pair linkage analyses. Genet Epidemiol. 1991;8(6):399–408. doi: 10.1002/gepi.1370080606. PMID: 1806409.

20. Adams PM, Stein SA, Palnitkar M, Anthony A, Gerrity L, Shanklin DR. Evaluation and characterization of the hypothyroid hyt/hyt mouse. I: Somatic and behavioral studies. Neuroendocrinology. 1989 Feb;49(2):138–43. doi: 10.1159/000125105. PMID: 2725835.

21. Stein SA, Oates EL, Hall CR, Grumbles RM, Fernandez LM, Taylor NA, Puett D, Jin S. Identification of a point mutation in the thyrotropin receptor of the *hyt/hyt* hypothyroid mouse. Mol Endocrinol. 1994 Feb;8(2):129–38. doi: 10.1210/mend.8.2.8170469. PMID: 8170469.

22. Ratty, A.K., Fitzgerald, L.W., Titeler, M., Glick, S.D., Mullins, J.J. and Gross, K.W., Circlers behavior exhibited by a transgenic insertional mutant, Mol. Brain Res., 8 (1990) 355–358.

23. Simon JR, Ghetti B. The weaver mutant mouse as a model of nigrostriatal dysfunction. Mol Neurobiol. 1994 Aug-Dec;9(1-3):183–9. doi: 10.1007/BF02816118. PMID: 7888095.

24. Richter A, Ebert U, Nobrega JN, Vallbacka JJ, Fedrowitz M, Löscher W. Immunohistochemical and neurochemical studies on nigral and striatal functions in the circling (ci) rat, a genetic animal model with spontaneous rotational behavior. Neuroscience. 1999 Mar;89(2):461–71. doi: 10.1016/s0306-4522(98)00321-2. PMID: 10077328.

25. Fedrowitz M, Potschka H, Richter A, Löscher W. A microdialysis study of striatal dopamine release in the circling rat, a genetic animal model with spontaneous lateralized rotational behavior. Neuroscience, 97 (2000), pp. 69–77

26. Burgos JR, Iresjö BM, Wärnåker S, Smedh U. Presence of TSH receptors in discrete areas of the hypothalamus and caudal brainstem with relevance for feeding controls-Support for functional significance. Brain Res. 2016 Jul 1;1642:278–286. doi: 10.1016/j.brainres.2016.04.007. Epub 2016 Apr 5. PMID: 27059392.

27. Ryu V, Gumerova A, Korkmaz F, Kang SS, Katsel P, Miyashita S, Kannangara H, Cullen L, Chan P, Kuo T, Padilla A, Sultana F, Wizman SA, Kramskiy N, Zaidi S, Kim SM, New MI, Rosen CJ, Goosens KA, Frolinger T, Haroutunian V, Ye K, Lizneva D, Davies TF, Yuen T, Zaidi M. Brain atlas for glycoprotein hormone receptors at single-transcript level. Elife. 2022 Sep 2;11:e79612. doi: 10.7554/eLife.79612. PMID: 36052994; PMCID: PMC9473692.

28. Kaczur V, Puskas LG, Nagy ZU, Miled N, Rebai A, Juhasz F, Kupihar Z, Zvara A, Hackler L Jr, Farid NR. Cleavage of the human thyrotropin receptor by ADAM10 is regulated by thyrotropin. J Mol Recognit. 2007 Sep-Oct;20(5):392–404. doi: 10.1002/jmr.851. PMID: 18074395.

29. Marazziti D, Golini E, Gallo A, Lombardi MS, Matteoni R, Tocchini-Valentini GP. Cloning of GPR37, a gene located on chromosome 7 encoding a putative G-protein-coupled peptide receptor, from a human frontal brain EST library. Genomics. 1997 Oct 1;45(1):68–77. doi: 10.1006/geno.1997.4900. PMID: 9339362.

30. Marazziti D, Mandillo S, Di Pietro C, Golini E, Matteoni R, and Tocchini-Valentini GP. GPR37 associates with the dopamine transporter to modulate dopamine uptake and behavioral responses to dopaminergic drugs, Proc. Natl. Acad. Sci. U.S.A. 104 (23) 9846–9851, 10.1073/pnas.0703368104 (2007).

31. Morató X, Luján R, López-Cano M, Gandía J, Stagljar I, Watanabe M, Cunha RA, Fernández-Dueñas V, Ciruela F. The Parkinson’s disease-associated GPR37 receptor interacts with striatal adenosine A_2A_ receptor controlling its cell surface expression and function in vivo. Sci Rep. 2017 Aug 25;7(1):9452. doi: 10.1038/s41598-017-10147-x. PMID: 28842709; PMCID: PMC5573386.

32. Morató X, Garcia-Esparcia P, Argerich J, Llorens F, Zerr I, Paslawski W, Borràs E, Sabidó E, Petäjä-Repo UE, Fernández-Dueñas V, Ferrer I, Svenningsson P, Ciruela F. Ecto-GPR37: a potential biomarker for Parkinson’s disease. Transl Neurodegener. 2021 Feb 26;10(1):8. doi: 10.1186/s40035-021-00232-7. PMID: 33637132; PMCID: PMC7908677.

33. Argerich, J, Garma, L.D., López-Cano, M. et al. GPR37 processing in neurodegeneration: a potential marker for Parkinson’s Disease progression rate. npj Parkinsons Dis. 10, 172 (2024). 10.1038/s41531-024-00788-x

34. Kitao Y, Imai Y, Ozawa K, Kataoka A, Ikeda T, Soda M. et al (2007). Pael receptor induces death of dopaminergic neurons in the substantia nigra via endoplasmic reticulum stress and dopamine toxicity, which is enhanced under condition of parkin inactivation. Hum. Mol. Genet.1650–60. 10.1093/hmg/ddl439

35. Murakami T, Shoji M, Imai Y, Inoue H, Kawarabayashi T, Matsubara E. et al (2004). Pael-R is accumulated in Lewy bodies of Parkinson’s disease.Ann. Neurol.55439–442. 10.1002/ana.20064

36. Lundius EG, Stroth N, Vukojević V, Terenius L, Svenningsson P. Functional GPR37 trafficking protects against toxicity induced by 6-OHDA, MPP+ or rotenone in a catecholaminergic cell line. J Neurochem. 2013 Feb;124(3):410–7. doi: 10.1111/jnc.12081. Epub 2012 Dec 6. PMID: 23121049.

37. Liu S, Bai T, Liu X, Zhao W, Li X, Sui Y and Feng J (2025) Role and regulatory mechanism of GPR37 in neurological diseases. Front. Cell. Neurosci. 19:1617682. doi: 10.3389/fncel.2025.1617682

38. Chaudhari N, Talwar P, Parimisetty A, Lefebvre d’Hellencourt C, Ravanan P. A molecular web: endoplasmic reticulum stress, inflammation, and oxidative stress. Front Cell Neurosci. 2014 Jul 29;8:213. doi: 10.3389/fncel.2014.00213. PMID: 25120434; PMCID: PMC4114208.

39. Chazenbalk GD, Tanaka K, Nagayama Y, Kakinuma A, Jaume JC, McLachlan SM, Rapoport B. Evidence that the thyrotropin receptor ectodomain contains not one, but two, cleavage sites. Endocrinology. 1997 Jul;138(7):2893–9. doi: 10.1210/endo.138.7.5259. PMID: 9202233.

40. Saal, K.-A., Galter, D., Roeber, S., Bähr, M., Tönges, L. and Lingor, P. (2017), Altered Expression of Growth Associated Protein-43 and Rho Kinase in Human Patients with Parkinson’s Disease. Brain Pathology, 27: 13–25. 10.1111/bpa.12346

41. Mitsumoto Y, Watanabe A, Mori A, Koga N (1998) Spontaneous regeneration of nigrostriatal dopaminergic neurons in MPTP-treated C57BL/6 mice. Biochem Biophys Res Commun 248: 660–663

42. Tönges L, Szegö EM, Hause P, Saal KA, Tatenhorst L, Koch JC, D Hedouville Z, Dambeck V, Kügler S, Dohm CP, Bähr M, Lingor P. Alpha-synuclein mutations impair axonal regeneration in models of Parkinson’s disease. Front Aging Neurosci. 2014 Sep 10;6:239. doi: 10.3389/fnagi.2014.00239. PMID: 25309425; PMCID: PMC4159996.

43. Yuan ZY, Yang J, Ma XW, Wang YY, Wang MW. Enriched environment elevates expression of growth associated protein-43 in the substantia nigra of SAMP8 mice. Neural Regen Res. 2018 Nov;13(11):1988–1994. doi: 10.4103/1673-5374.239447. PMID: 30233074; PMCID: PMC6183044.

44. Panagiotakopoulou V, Botsakis K, Delis F, Mourtzi T, Tzatzarakis MN, Dimopoulou A, Poulia N, Antoniou K, Stathopoulos GT, Matsokis N, Charalampopoulos I, Gravanis A, Angelatou F. Anti-neuroinflammatory, protective effects of the synthetic microneurotrophin BNN-20 in the advanced dopaminergic neurodegeneration of “weaver” mice. Neuropharmacology. 2020 Mar 15;165:107919. doi: 10.1016/j.neuropharm.2019.107919. Epub 2019 Dec 23. PMID: 31877321.

45. Mourtzi, T., Dimitrakopoulos, D., Kakogiannis, D. et al. Characterization of substantia nigra neurogenesis in homeostasis and dopaminergic degeneration: beneficial effects of the microneurotrophin BNN-20. Stem Cell Res Ther 12, 335 (2021). 10.1186/s13287-021-02398-3

46. Liu Y, Yang H, Liang C, Huang X, Deng X, Luo Z. Expression of functional thyroid-stimulating hormone receptor in microglia. Ann Endocrinol (Paris). 2022 Feb;83(1):40–45. doi: 10.1016/j.ando.2021.11.009. Epub 2021 Dec 9. PMID: 34896340.

47. Zhang, H., Jiang, S., Zhu, T. et al. Thyroid-stimulating hormone receptor mediates peripheral–central neuroimmune crosstalk in autoimmune thyroid diseases. BMC Med (2026). 10.1186/s12916-026-04957-y

48. Endo T, Kobayashi T. Thyroid-stimulating hormone receptor in brown adipose tissue is involved in the regulation of thermogenesis. Am J Physiol Endocrinol Metab. 2008 Aug;295(2):E514–8. doi: 10.1152/ajpendo.90433.2008. Epub 2008 Jun 17. PMID: 18559984.

49. Perez, R.G.; Waymire, J.C.; Lin, E.; Liu, J.J.; Guo, F.; Zigmond, M.J. A role for α-synuclein in the regulation of dopamine biosynthesis. J. Neurosci. 2002, 22, 3090–3099

50. Robertson DC, Schmidt O, Ninkina N, Jones PA, Sharkey J, Buchman VL. Developmental loss and resistance to MPTP toxicity of dopaminergic neurones in substantia nigra pars compacta of gamma-synuclein, alpha-synuclein and double alpha/gamma-synuclein null mutant mice. J Neurochem. 2004 Jun;89(5):1126–36. doi: 10.1111/j.1471-4159.2004.02378.x. PMID: 15147505.

51. Al-Wandi A, Ninkina N, Millership S, Williamson SJ, Jones PA, Buchman VL. Absence of alpha-synuclein affects dopamine metabolism and synaptic markers in the striatum of aging mice. Neurobiol Aging. 2010 May;31(5):796–804. doi: 10.1016/j.neurobiolaging.2008.11.001. Epub 2008 Dec 20. PMID: 19097673; PMCID: PMC3146702.

52. Zhang X, Gao F, Wang D, Li C, Fu Y, He W and Zhang J (2018) Tau Pathology in Parkinson’s Disease. Front. Neurol. 9:809. doi: 10.3389/fneur.2018.00809

53. Wang, Q., Liu, Z., Wang, Y. et al. Quantitative chemoproteomics reveals dopamine’s protective modification of Tau. Nat Chem Biol 21, 1341–1350 (2025). 10.1038/s41589-025-01849-9

54. Zheng, M., Jiao, L., Tang, X., Xiang, X., Wan, X., Yan, Y., Li, X., Zhang, G., Li, Y., Jiang, B., Cai, H. and Lin, X. (2017), Tau haploinsufficiency causes prenatal loss of dopaminergic neurons in the ventral tegmental area and reduction of transcription factor orthodenticle homeobox 2 expression. The FASEB Journal, 31: 3349–3358. 10.1096/fj.201601303R

55. Galvin JE, Lee VM, Trojanowski JQ. Synucleinopathies: Clinical and Pathological Implications. Arch Neurol. 2001;58(2):186–190. doi:10.1001/archneur.58.2.186

56. Martí M. Tolosa J.E., Campdelacreu J. (2003). Clinical overview of the synucleinopathies.Mov. Disord.1821–27. 10.1002/mds.10559

57. Masliah E, Rockenstein E, Veinbergs I, Mallory M, Hashimoto M, Takeda A, Sagara Y, Sisk A, Mucke L. Dopaminergic loss and inclusion body formation in alpha-synuclein mice: implications for neurodegenerative disorders. Science. 2000 Feb 18;287(5456):1265–9. doi: 10.1126/science.287.5456.1265. PMID: 10678833.

58. Kirik, D.; Rosenblad, C.; Burger, C.; Lundberg, C.; Johansen, T.E.; Muzyczka, N.; Mandel, R.J.; Bijorklund, A. Parkinson like neurodegeneration induced by targeted overexpression of α-synuclein in the nigrostriatal system. Neurosci., 2002, 22, 2780–2790.

59. Shun, Y.; Ziaohong, Z.; Yaohua, L.; Chen, Z.; Ming, Z.; Zhang, Y.A.; Ueda, K.; Chan, P. Inhibition of tyrosine hydroxylase expression in α-synuclein-transfected dopaminergic neuronal cells. Neurosci. Lett., 2004, 367, 34–37

60. Padilla-Godínez FJ, Vázquez-García ER, Trujillo-Villagrán MI, Soto-Rojas LO, Palomero-Rivero M, Hernández-González O, Pérez-Eugenio F, Collazo-Navarrete O, Arias-Carrión O and Guerra-Crespo M (2025) α-synuclein and tau: interactions, cross-seeding, and the redefinition of synucleinopathies as complex proteinopathies. Front. Neurosci. 19:1570553. doi: 10.3389/fnins.2025.1570553

61. Dimopoulou A, Panagiotakopoulou V, Mourtzi T, Kazanis I, Angelatou F. 2024. Alpha-synuclein pathology in the “weaver” mouse, a genetic model of dopaminergic denervation. microPublication Biology. 10.17912/micropub.biology.001156.

62. Borcherding DC, Hugo ER, Idelman G, De Silva A, Richtand NW, Loftus J, Ben-Jonathan N. Dopamine receptors in human adipocytes: expression and functions. PLoS One. 2011;6(9):e25537. doi: 10.1371/journal.pone.0025537. Epub 2011 Sep 26. PMID: 21966540; PMCID: PMC3180449.

63. Cardoso F, Klein Wolterink RGJ, Godinho-Silva C, Domingues RG, Ribeiro H, da Silva JA, Mahú I, Domingos AI, Veiga-Fernandes H. Neuro-mesenchymal units control ILC2 and obesity via a brain-adipose circuit. Nature. 2021 Sep;597(7876):410–414. doi: 10.1038/s41586-021-03830-7. Epub 2021 Aug 18. PMID: 34408322; PMCID: PMC7614847.

64. Parimisetty A, Dorsemans AC, Awada R, Ravanan P, Diotel N, Lefebvre d’Hellencourt C. Secret talk between adipose tissue and central nervous system via secreted factors-an emerging frontier in the neurodegenerative research. J Neuroinflammation. 2016 Mar 24;13(1):67. doi: 10.1186/s12974-016-0530-x. PMID: 27012931; PMCID: PMC4806498.

65. Löscher W. Abnormal circling behavior in rat mutants and its relevance to model specific brain dysfunctions. Neurosci Biobehav Rev. 2010 Jan;34(1):31–49. doi: 10.1016/j.neubiorev.2009.07.001. Epub 2009 Jul 14. PMID: 19607857.

66. Löscher, W. (2010). Rat Mutants with Lateralized Rotational Behavior for Studying Disturbances in Cerebral Asymmetries and Their Involvement in Brain Disorders. In: Kalueff, A., Bergner, C. (eds) Transgenic and Mutant Tools to Model Brain Disorders. Neuromethods, vol 44. Humana Press. 10.1007/978-1-60761-474-6_3

67. Dawe, GS., Ratty, AK. The *chakragati* mouse: A mouse model for rapid in vivo screening of antipsychotic drug candidates. (2007) Biotechnology Journal 2(11):1344–1352

68. Koshikawa, N. Role of the nucleus accumbens and the striatum in the production of turning behavior in intact rats. (1994) Rev. Neurosci. 5: 331–346.

69. Schirmer M, Kaiser A, Lessenich A, Lindemann S, Fedrowitz M, Gernert M, Löscher W. Auditory and vestibular defects and behavioral alterations after neonatal administration of streptomycin to Lewis rats: Similarities and differences to the circling (ci2/ci2) Lewis rat mutant. Brain Res. 2007 Jun 25;1155:179–95. doi: 10.1016/j.brainres.2007.04.012. Epub 2007 Apr 11. PMID: 17493596.

70. Liu Y, Zhou L, Chen X, Tian E, Lu Y, Wu P, Zhang S, Wang J. Vestibular disorders and monoamine neurotransmitters: Current evidence. iScience. 2026 Jun 23;29(7):116401. doi: 10.1016/j.isci.2026.116401. PMID: 42389603; PMCID: PMC13319937.

71. Sidman RL., Green, MC., Appel, SH. (1965) Catalog of the neurological mutants of the mouse (Harvard UP, Cambridge, MA).

72. Peng, J., Xie, L., Stevenson, FF., Melov, S., Di Monte, D., Andersen, JK. Nigrostriatial Dopaminergic Neurodegeneration in the Weaver Mouse Is Mediated via Neuroinflammation and Alleviated by Minocycline Administration. (2006) The Journal of Neuroscience, 26(45):11644–11651

73. Coscia EM, Fentress JC. Neurological dysfunction expressed in the grooming behavior of developing weaver mutant mice. Behav Genet. 1993 Nov;23(6):533–41. doi: 10.1007/BF01068144. PMID: 8129695.

74. Vogelweid, C. M., T. Verina, J. Norton, R. Harruff, and B. Ghetti.1993. Hypospermatogenesis is the cause of infertility in themale weaver mutant mouse. J. Neurogenet. 9: 89–104.

75. Harrison, S. M. W., and S. Roffler-Tarlov. 1994. Male-sterile phenotype of the neurological mouse mutant weaver. Dev.Dynam. 200: 26–38.

76. McGee, J., & Walsh, E. J. (2001). Hypothyroidism in the Tshr Mutant Mouse. In J. F. Willott, Handbook of Mouse Auditory Research From Behavior to Molecular Biology (pp. 537–555). CRC Press.

77. Blum M, Weickert C, Carrasco E. The weaver GIRK2 mutation leads to decreased levels of serum thyroid hormone: characterization of the effect on midbrain dopaminergic neuron survival. Exp. Neurol. 1999;160:413–424. doi: 10.1006/exnr.1999.7231.

78. Jiang JY, Umezu M, Sato E. Characteristics of infertility and the improvement of fertility by thyroxine treatment in adult male hypothyroid rdw rats. Biol Reprod. 2000 Dec;63(6):1637–41. doi: 10.1095/biolreprod63.6.1637. PMID: 11090430.

79. Marians RC, Ng L, Blair HC, Unger P, Graves PN, Davies TF. Defining Thyrotropin-Dependent and -Independent Steps of Thyroid Hormone Synthesis by Using Thyrotropin Receptor-Null Mice. Proc Natl Acad Sci USA (2002) 99(24):15776–81. 10.1073/pnas.242322099

80. Pichurin PN, Pichurina O, Marians RC, Chen CR, Davies TF, Rapoport B, McLachlan SM. Thyrotropin receptor knockout mice: studies on immunological tolerance to a major thyroid autoantigen. Endocrinology. 2004 Mar;145(3):1294–301. doi: 10.1210/en.2003-1384. Epub 2003 Nov 20. PMID: 14630711.

81. Yang J, Yi N, Zhang J, He W, He D, Wu W, Xu S, Li F, Fan G, Zhu X, Xue Z, Zhou W. Generation and characterization of a hypothyroidism rat model with truncated thyroid stimulating hormone receptor. Sci Rep. 2018 Mar 5;8(1):4004. doi: 10.1038/s41598-018-22405-7. PMID: 29507327; PMCID: PMC5838214.

82. Li L, Zhou FM. Parallel dopamine D1 receptor activity dependence of l-Dopa-induced normal movement and dyskinesia in mice. Neuroscience. 2013 Apr 16;236:66–76. doi: 10.1016/j.neuroscience.2012.12.065. Epub 2013 Jan 26. PMID: 23357114; PMCID: PMC3616626.

83. Dunnett SB (2005) Motor functions of the nigrostriatal dopamine system: studies of lesions and behaviour. In: Dunnett SB, Bentivoglio M, Björklund A, Hökfelt T (eds) Handbook of Chemical Neuroanatomy. Vol. 21. Dopamine. Elsevier, pp 235–299

84. Hefti F, Melamed E, Sahakian BJ, Wurtman RJ. Circlers behavior in rats with partial, unilateral nigro-striatal lesions: effect of amphetamine, apomorphine, and DOPA. Pharmacol Biochem Behav. 1980 Feb;12(2):185–8. doi: 10.1016/0091-3057(80)90353-6. PMID: 7189592.

85. Kääriäinen, T.M., Käenmäki, M., Forsberg, M.M., Oinas, N., Tammimäki, A. and Männistö, P.T. (2012), Unpredictable Rotational Responses to L-dopa in the Rat Model of Parkinson’s Disease: the Role of L-dopa Pharmacokinetics and Striatal Dopamine Depletion. Basic & Clinical Pharmacology & Toxicology, 110: 162–170. 10.1111/j.1742-7843.2011.00782.x

86. Metz GA, Whishaw IQ. Drug-induced rotation intensity in unilateral dopamine-depleted rats is not correlated with end point or qualitative measures of forelimb or hindlimb motor performance. Neuroscience. 2002;111(2):325–36. doi: 10.1016/s0306-4522(02)00013-1. PMID: 11983318.

87. Engeln, M., Fasano, S., Ahmed, S.H., Cador, M., Baekelandt, V., Bezard, E. and Fernagut, P.-O. (2013), Levodopa gains psychostimulant-like properties after nigral dopaminergic loss. Ann Neurol., 74: 140–144. 10.1002/ana.23881

88. Poisson CL, Engel L and Saunders BT (2021) Dopamine Circlersuit Mechanisms of Addiction-Like Behaviors. Front. Neural Circlersuits 15:752420. doi: 10.3389/fncir.2021.752420

89. Plewnia, C., Masini, D. & Fisone, G. Rewarding properties of L-Dopa in experimental parkinsonism are mediated by sensitized dopamine D1 receptors in the dorsal striatum. Mol Psychiatry 30, 976–985 (2025). 10.1038/s41380-024-02721-3

90. Calebiro D., de Filippis T., Lucchi S., et al.: Intracellular entrapment of wild-type TSH receptor by oligomerization with mutants linked to dominant TSH resistance. Hum Mol Genet 2005; 14: pp. 2991–3002.

91. Tansey MG, Goldberg MS. Neuroinflammation in Parkinson’s disease: its role in neuronal death and implications for therapeutic intervention. Neurobiol Dis. 2010;37:510–8. doi: 10.1016/j.nbd.2009.11.004.

92. Hetz, C., Saxena, S. ER stress and the unfolded protein response in neurodegeneration. Nat Rev Neurol 13, 477–491 (2017). 10.1038/nrneurol.2017.99

93. García-González P, Cabral-Miranda F, Hetz C, Osorio F. Interplay Between the Unfolded Protein Response and Immune Function in the Development of Neurodegenerative Diseases. Front Immunol. 2018 Nov 2;9:2541. doi: 10.3389/fimmu.2018.02541. PMID: 30450103; PMCID: PMC6224445.

94. García-Domínguez, M. Neuroinflammation: Mechanisms, Dual Roles, and Therapeutic Strategies in Neurological Disorders. Curr. Issues Mol. Biol. 2025, 47, 417. 10.3390/cimb47060417

95. Block ML, Zecca L, Hong JS (2007). Microglia-mediated neurotoxicity: Uncovering the molecular mechanisms. Nat Rev Neurosci 8:57–69.

96. Kim DK, Choi H, Lee W, Choi H, Hong SB, Jeong JH, Han J, Han JW, Ryu H, Kim JI, Mook-Jung I. Brain hypothyroidism silences the immune response of microglia in Alzheimer’s disease animal model. Sci Adv. 2024 Mar 15;10(11):eadi1863. doi: 10.1126/sciadv.adi1863. Epub 2024 Mar 15. PMID: 38489366; PMCID: PMC10942107.

97. Liu, D.; Jin, L.; Wang, H.; Zhao, H.; Zhao, C.; Duan, C.; Lu, L.; Wu, B.; Yu, S.; Chan, P. Silencing α-synuclein gene expression enhances tyrosine hydroxylase activity in MN9D cells. Neurochem. Res. 2008, 33, 1401–1409.

98. Aranda-Abreu, G.E.; Rojas-Durán, F.; Hernández-Aguilar, M.E.; Herrera-Covarrubias, D.; García-Hernández, L.I.; Toledo-Cárdenas, M.R.; Chi-Castañeda, D. The Role of Tau in Neuronal Function and Neurodegeneration. Neurol. Int. 2025, 17, 75. 10.3390/neurolint17050075

99. Chen K, Martens YA, Meneses A, Ryu DH, Lu W, Raulin AC, Li F, Zhao J, Chen Y, Jin Y, Linares C, Goodwin M, Li Y, Liu CC, Kanekiyo T, Holtzman DM, Golde TE, Bu G, Zhao N. LRP1 is a neuronal receptor for α-synuclein uptake and spread. Mol Neurodegener. 2022 Sep 2;17(1):57. doi: 10.1186/s13024-022-00560-w. PMID: 36056345; PMCID: PMC9438229.

100. Jin M, Wang S, Gao X, Zou Z, Hirotsune S, Sun L. Pathological and physiological functional cross-talks of α-synuclein and tau in the central nervous system. Neural Regen Res. 2024. Apr; 19 (4): 855–862. Doi: 104103/1673-5374.382231. PMID: 37843221; PMCID: PMC10664117

101. Webster JM, Yang Y, Miller AT, Zane A, Scholz K, Stone WJ, Mudium N, Corbin-Stein NJ, Won W, Stoll AC, Greathouse KM, Cooper NH, Long LF, Manuel PN, Herskowitz JH, Yacoubian TA, Tyrrell DJ, Sandoval IM, Manfredsson FP, Kordower JH, Harms AS. Tau, amyloid-β and α-synuclein co-pathologies synergistically enhance neuroinflammation and hippocampal neuron loss. Neurobio of Disease 221, 1073233 (2026) doi.org/10.1016/j.nbd.2026.107323

102. Waxman EA and Giasson BI. Induction of intracellular tau aggregation is promoted by alpha-synuclein seeds, and provides novel insights into the hyperphosphorylation of tau. J Neurosci Offic J Soc Neurosci. (2011) 31:7604–18. 10.1523/JNEUROSCI.0297-11.2011

103. Lin YM, Banoth D, Wali MH, Bekova K, Abdulla N, Gurugubelli S, Khan S. The Role of Alpha-Synuclein and Tubulin-Associated Unit (Tau) Proteins in the Diagnosis, Prognosis, and Treatment of Parkinson’s Disease: A Systematic Review. Cureus. 2024 Jul 17;16(7):e64766. doi: 10.7759/cureus.64766. Erratum in: Cureus. 2025 Aug 24;17(8):c253. doi: 10.7759/cureus.c253. PMID: 39156411; PMCID: PMC11330161.

104. Perez-Villalba, A., Sirerol-Piquer, M.S., Soriano-Cantón, R. et al. Dopaminergic neuron loss in mice due to increased levels of wild-type human α-Synuclein only takes place under conditions of accelerated aging. Sci Rep 14, 2490 (2024). 10.1038/s41598-024-53093-1

105. Senapati S, Sciortino A, Samples M, Shchankin N, Zhao Y, Montalbano M, Kayed R. Human Wild-Type α-Synuclein Drives Progressive Tau Pathology in a Disease-Relevant Mouse Model of Synucleinopathy. Res Sq [Preprint]. 2025 Dec 3:rs.3.rs-8166445. doi: 10.21203/rs.3.rs-8166445/v1. PMID: 41377958; PMCID: PMC12687819.

106. Tanaka H, Lee S, Martinez-Valbuena I, Couto B, Tartaglia MC, de Gordoa JS, Erro ME, Lang AE, Forrest SL, Kovacs GG. Ageing-related tau astrogliopathy severely affecting the substantia nigra. Neuropathol Appl Neurobiol. 2024 Aug;50(4):e13000. doi: 10.1111/nan.13000. PMID: 39036836.

107. Zhao, Ming, Stefan Momma, Kioumars Delfani, et al. “Evidence for Neurogenesis in the Adult Mammalian Substantia Nigra.” Proceedings of the National Academy of Sciences of the United States of America 100, no. 13 (2003): 7925–30. http://www.jstor.org/stable/3139848.

108. Ni A and Ernst C (2022) Evidence That Substantia Nigra Pars Compacta Dopaminergic Neurons Are Selectively Vulnerable to Oxidative Stress Because They Are Highly Metabolically Active. Front. Cell. Neurosci. 16:826193. doi: 10.3389/fncel.2022.826193

109. Oo TF, Blazeski R, Harrison SM, Henchcliffe C, Mason CA, Roffler-Tarlov SK, Burke RE. Neuron death in the substantia nigra of weaver mouse occurs late in development and is not apoptotic. J Neurosci. 1996 Oct 1;16(19):6134–45. doi: 10.1523/JNEUROSCI.16-19-06134.1996. PMID: 8815896; PMCID: PMC6579170.

110. Douhou A, Debeir T, Michel PP, Stankovski L, Oueghlani-Bouslama L, Verney C, Raisman-Vozari R. Differential activation of astrocytes and microglia during post-natal development of dopaminergic neuronal death in the weaver mouse. Brain Res Dev Brain Res. 2003 Oct 10;145(1):9–17. doi: 10.1016/s0165-3806(03)00190-1.

111. Hyung H, Jang S, Kim SY, Bae JE, Park JY, Lim SG, Ko J, Jang S, Kim JB, Chae HY, Park S, Yi J, Choi DK, Kim MO, Lee HS, Cho DH, Young Ryoo Z. Down-regulation of HSPA9 reduces tyrosine hydroxylase-positive neurons in mouse substantia nigra and induces Parkinson’s disease-like motor impairments. Anim Cells Syst (Seoul). 2025 Oct 14;29(1):615–627. doi: 10.1080/19768354.2025.2569875. PMID: 41104322; PMCID: PMC12523465.

112. Romero Garavito A, Díaz Martínez V, Juárez Cortés E, Negrete Díaz JV and Montilla Rodríguez LM (2025) Impact of physical exercise on the regulation of brain-derived neurotrophic factor in people with neurodegenerative diseases. Front. Neurol. 15:1505879. doi: 10.3389/fneur.2024.1505879

113. Fedrowitz M, Lindemann S, Löscher W, Gernert M. Altered spontaneous discharge rate and pattern of basal ganglia output neurons in the circling (ci2) rat mutant. Neuroscience. 2003;118(3):867–78. doi: 10.1016/s0306-4522(02)00939-9. PMID: 12710993.

114. Paquette C, Franzén E, Jones GM, Horak FB. Walking in circles: navigation deficits from Parkinson’s disease but not from cerebellar ataxia. Neuroscience. 2011 Sep 8;190:177–83. doi: 10.1016/j.neuroscience.2011.06.020. Epub 2011 Jun 14. PMID: 21704129; PMCID: PMC3156363.

115. Mundorf A, Matsui H, Ocklenburg S, Freund N. Asymmetry of turning behavior in rats is modulated by early life stress. Behav. Brain Res., 393 (2020).

116. Mundorf, A., & Ocklenburg, S. (2021). The Clinical Neuroscience of Lateralization (1st ed.). Routledge. 10.4324/9781003082507

117. Morrison BE. Discovery of nigral dopaminergic neurogenesis in adult mice. Neural Regen Res. 2016 Jun;11(6):878–81. doi: 10.4103/1673-5374.184449. PMID: 27482200; PMCID: PMC4962569.

118. Arzate DM, Guerra-Crespo M, Covarrubias L. Induction of typical and atypical neurogenesis in the adult substantia nigra after mouse embryonic stem cells transplantation. Neuroscience. 2019 Jun 1;408:308–326. doi: 10.1016/j.neuroscience.2019.03.042. Epub 2019 Apr 26. PMID: 31034794.

119. Munhoz RP, Moro A, Silveira-Moriyama L, Teive HA. Non-motor signs in Parkinson’s disease: a review. Arquivos de neuro-psiquiatria. 2015;73:454–62.

120. Rossi, M., Merello, M., & Perez-Lloret, S. (2015). Management of constipation in Parkinson’s disease. Expert opinion on pharmacotherapy, 16(4), 547–557.

121. Ryan, BC and Vandenbergh, JG. Intrauterine position effects. Neuroscience & Biobehavioral Reviews, Volume 26, Issue 6, 2002, Pages 665–678, ISSN 0149-7634, 10.1016/S0149-7634(02)00038-6.

122. Gillies GE, Virdee K, Pienaar I, Al-Zaid F, Dalley JW. Enduring, Sexually Dimorphic Impact of In Utero Exposure to Elevated Levels of Glucocorticoids on Midbrain Dopaminergic Populations. Brain Sci. 2016 Dec 30;7(1):5. doi: 10.3390/brainsci7010005. PMID: 28042822; PMCID: PMC5297294.

123. Ferrer I, López-Gonzalez I, Carmona M, Dalfó E, Pujol A, Martínez A. Neurochemistry and the non-motor aspects of PD. Neurobiol Dis. 2012 Jun;46(3):508–26. doi: 10.1016/j.nbd.2011.10.019. PMID: 22737710.

124. Madelung, C.F., Løkkegaard, A., Fuglsang, S.A. et al. High-resolution mapping of substantia nigra in Parkinson’s disease using 7 tesla magnetic resonance imaging. npj Parkinsons Dis. 11, 113 (2025). 10.1038/s41531-025-00972-7

125. Cottam NC, Ofori K, Bryant M, Rogge JR, Hekmatyar K, Sun J, Charvet CJ. From circuits to lifespan: translating mouse and human timelines with neuroimaging based tractography. bioRxiv [Preprint]. 2024 Jul 29:2024.07.28.605528. doi: 10.1101/2024.07.28.605528. Update in: *J Neurosci*. 2025 Mar 19;45(12):e1429242025. doi: 10.1523/JNEUROSCI.1429-24.2025. PMID: 39131378; PMCID: PMC11312435.

126. Abramowicz MJ, Duprez L, Parma J, Vassart G, Heinrichs C. Familial congenital hypothyroidism due to inactivating mutation of the thyrotropin receptor causing profound hypoplasia of the thyroid gland. J Clin Invest. 1997 Jun 15;99(12):3018–24. doi: 10.1172/JCI119497. PMID: 9185526; PMCID: PMC508154.

127. Duprez L, Parma J, Van Sande J, Rodien P, Dumont JE, Vassart G, Abramowicz M. TSH Receptor Mutations and Thyroid Disease. Trends Endocrinol Metab. 1998 May-Jun;9(4):133–40. doi: 10.1016/s1043-2760(98)00036-8. PMID: 18406256.

128. Vigone MC, Di Frenna M, Guizzardi F, Gelmini G, de Filippis T, Mora S, Caiulo S, Sonnino M, Bonomi M, Persani L, Weber G. Mild TSH resistance: Clinical and hormonal features in childhood and adulthood. Clin Endocrinol (Oxf). 2017 Nov;87(5):587–596. doi: 10.1111/cen.13387. Epub 2017 Jul 6. PMID: 28561265.

129. Jang D, Morgan SJ, Klubo-Gwiezdzinska J, Banga JP, Neumann S, Gershengorn MC. Thyrotropin, but Not Thyroid-Stimulating Antibodies, Induces Biphasic Regulation of Gene Expression in Human Thyrocytes. Thyroid. 2020 Feb;30(2):270–276. doi: 10.1089/thy.2019.0418. Epub 2020 Jan 28. PMID: 31805824; PMCID: PMC7047096.

130. Neumann S, Malik SS, Marcus-Samuels B, Eliseeva E, Jang D, Klubo-Gwiezdzinska J, Krieger CC, Gershengorn MC. Thyrotropin Causes Dose-dependent Biphasic Regulation of cAMP Production Mediated by G_s_ and G_i/o_ Proteins. Mol Pharmacol. 2020 Jan;97(1):2–8. doi: 10.1124/mol.119.117382. Epub 2019 Nov 8. PMID: 31704717; PMCID: PMC6864415.

131. Postiglione, M., Parlato, R., Rodriguez-Mallon, A., Rosica, A., Mithbaokar, P., Maresca, M., Mariana, R., Davies, T., Zannini, M., De Felice, M., Di Lauro, R. Role of the thyroid-stimulating hormone receptor signaling in development and differentiation of the thyroid gland. (2002). PNAS 99(24):15462–15467

132. Gu, W., Du, G., Kopp, P., Rentoumis, A., Albanese, C., Kohn, LD., Madison, LD., Jameson, JL. The Thyrotropin (TSH) Receptor Transmembrane Domain Mutation (Pro556-Leu) in the Hypothyroid hyt/hyt Mouse Results in Plasma Membrane Targeting But Defective TSH Binding. (1995) Endocrinology 136 (7) 3146–3153.

133. Wen G, Ringseis R, Eder K. Endoplasmic reticulum stress inhibits expression of genes involved in thyroid hormone synthesis and their key transcriptional regulators in FRTL-5 thyrocytes. PLoS One. 2017 Nov 2;12(11):e0187561. doi: 10.1371/journal.pone.0187561. PMID: 29095946; PMCID: PMC5667865.

134. Cangul H, Morgan NV, Forman JR, Saglam H, Aycan Z, Yakut T, Gulten T, Tarim O, Bober E, Cesur Y, Kirby GA, Pasha S, Karkucak M, Eren E, Cetinkaya S, Bas V, Demir K, Yuca SA, Meyer E, Kendall M, Hogler W, Barrett TG, Maher ER. Novel TSHR mutations in consanguineous families with congenital nongoitrous hypothyroidism. Clin Endocrinol (Oxf). 2010 Nov;73(5):671–7. doi: 10.1111/j.1365-2265.2010.03849.x. PMID: 20718767.

135. Nadeali Z, Mohammadi-Zaniani Z, Biglari S, Molavi N, Zardoui K, Mirfendereski S, Hashemipour M, Tabatabaiefar MA and Polychronakos C (2025) Investigating TSHR gene variants in consanguineous families: novel insights into variable expression in familial congenital hypothyroidism. Front. Endocrinol. 16:1559281. doi: 10.3389/fendo.2025.1559281

136. Hukema FW, Hetty S, Kagios C, Zelleroth S, Fanni G, Pereira MJ, Svensson MK, Sundbom M, Nilsson A, Andrén PE, Roman E, Eriksson JW. Abundance of dopamine and its receptors in the brain and adipose tissue following diet-induced obesity or caloric restriction. Transl Res. 2025 Jun;280:41–54. doi: 10.1016/j.trsl.2025.05.001. Epub 2025 May 8. PMID: 40345434.

137. Krieger CC, Neumann S, Place RF, Marcus-Samuels B, Gershengorn MC. Bidirectional TSH and IGF-1 receptor cross talk mediates stimulation of hyaluronan secretion by Graves’ disease immunoglobins. J Clin Endocrinol Metab. 2015;100(3):1071–1077. doi:10.1210/jc.2014-3566. PMCID: PMC4333041.

138. Krieger CC, Perry JD, Morgan SJ, Kahaly GJ, Gershengorn MC. TSH/IGF-1 Receptor Cross-Talk Rapidly Activates Extracellular Signal-Regulated Kinases in Multiple Cell Types. Endocrinology. 2017 Oct 1;158(10):3676–3683. doi: 10.1210/en.2017-00528. PMID: 28938449; PMCID: PMC5659693.

139. Krieger CC, Neumann S, Gershengorn MC. TSH/IGF1 receptor crosstalk: mechanism and clinical implications. Pharmacology & Therapeutics. 2020; 209:107502. doi:10.1016/j.pharmthera.2020.107502. PMCID: PMC7187798.

140. Mouri A, Hoshino Y, Narusawa S, Ikegami K, Mizoguchi H, Murata Y, Yoshimura T, Nabeshima T. Thyrotropin receptor knockout changes monoaminergic neuronal system and produces methylphenidate-sensitive emotional and cognitive dysfunction. Psychoneuroendocrinology. 2014 Oct;48:147–61. doi: 10.1016/j.psyneuen.2014.05.021. Epub 2014 Jun 24. PMID: 25016105.

141. Chen, S.-F.; Yang, Y.-C.; Hsu, C.-Y.; Shen, Y.-C. Risk of Parkinson’s disease in patients with hypothyroidism: A nationwide population-based cohort study. Park. Relat. Disord. 2020, 74, 28–32.

142. Charoenngam, N.; Rittiphairoj, T.; Ponvilawan, B.; Prasongdee, K. Thyroid dysfunction and risk of Parkinson’s disease: A systematic review and meta-analysis. Front. Endocrinol. 2022, 13, 863281

143. Xu, J.; Zhao, C.; Liu, Y.; Xu, C.; Qin, B.; Liang, H. Genetic correlation between thyroid hormones and Parkinson’s disease. Clin. Exp. Immunol. 2022, 208, 372–379.

144. Noben-Trauth, K., Johnson, K. Inheritance patterns of progressive hearing loss in laboratory strains in mice. (2009) Brain Research 1277:42-51

145. Dawson VL, Dawson TM. Animal Models of Parkinson’s Disease. Cold Spring Harb Perspect Med. 2025 Dec 1;15(12):a041644. doi: 10.1101/cshperspect.a041644. PMID: 40983494; PMCID: PMC12667399.

146. Guyenet, S. J., Furrer, S. A., Damian, V. M., Baughan, T. D., La Spada, A. R., Garden, G. A. A Simple Composite Phenotype Scoring System for Evaluating Mouse Models of Cerebellar Ataxia. J. Vis. Exp. (39), e1787, doi:10.3791/1787 (2010).

